# Rewiring the soil-plant axis to strengthen grapevine resistance against trunk diseases: From soil microbiomes to systemic immunity in grapevine

**DOI:** 10.64898/2026.12.09.772042

**Authors:** Islam M. Khattab, Peter Nick, Anne-Kristin Kaster

**Affiliations:** Department of Molecular Cell Biology, Joseph Gottlieb Kölreuter Institute of Plant Science (JKIP), Karlsruhe Institute of Technology, Karlsruhe, Germany; Institute for Biological Interfaces 5 (IBG5), Karlsruhe Institute of Technology, Eggenstein-Leopoldshafen, Germany

## Abstract

Promoted by climate change, Grapevine Trunk Diseases (GTDs) pose a major threat to viticulture. While resistance breeding against GTDs is difficult, we tested whether activating soil with compost and biochar can prime grapevine resistance against the aggressive GTD pathogen *Neofusicoccum parvum*. Combining *in-planta* infection assays, metagenomics and metabolomics, with cellular assays, we show restricted wood colonisation, decreased formation of 4-hydroxyphenylacetic acid, a fungal suppressor of plant immunity, and higher stilbene levels in wood and roots. This systemic plant response correlated with shifts in wood and rhizomicrobiome communities. Upon soil activation, motile, Gram-negative bacteria proliferated, followed by accumulation of microbial elicitors (cyclic AMP, xanthine, UDP-GlcNAc, squalene, pipecolic acid), triggering distinct immune pathways in grapevine. Thus, soil activation represents a fast, sustainable approach for grapevine resistance against GTDs.

## Introduction

Climate change has challenged viticulture by emerging Grapevine Trunk Diseases (GTDs), considered as the most destructive problem for viticulture^1^, comprising different forms, e.g. Botryosphaeria dieback, Esca, Eutypa dieback, and Black-Foot diseases. The responsible *Basidiomycetes* and *Ascomycetes*^1,2^ are conditional pathogens, deviating from Koch’s postulates. They can live for many years as peaceful endophytes, but change to necrotrophy when the host becomes stressed. For the aggressive fungus *Neofusicoccum parvum* stress-induced accumulation of ferulic acid is perceived as plant-surrender signal promoting virulence^3^. Vigorous accumulation of stilbene phytoalexins can constrain outbreak^4^. Certain genotypes of the ancestral *Vitis sylvestris* can contain disease progression, but breeding for GTD resistance is time consuming. Consequently, it is crucial to search for fast alternative approaches.

Analogous to human gut enterotypes^5,6^, plants can attract beneficial microbiota to cope with environmental challenges^7^ and fight with pathogens^8^. The essential role of the rhizomicrobiome for plant development and resilience stimulated the term “second plant genome”^7,9^. In fact, the outcome of soil-borne diseases often depends on rhizomicrobiome structure, rather than pathogen abundance alone. For instance, wilt incidence is accompanied by depletion of *Bacillota* and *Actinomycetota* in the tomato rhizomicrobiome, while addition of specific taxa could induce systemic resistance against wilt ^10^. Likewise, transplanting a rhizomicrobiome from wilt-resistant to susceptible tomatoes reduced disease incidence^11^. There are also systemic effects on the aboveground microbiome as shown for Downy Mildew in Arabidopsis^12^.

Addition of compost, as diverse reservoir of microorganisms, can mitigate vascular wilt diseases in tomato and cucumber driven by *Fusarium* and *Verticillium*^13,14^, linked with promotion of specific *Actinomycetota* and *Bacillota*. This mitigating capacity linked to specific changes in microbiome composition can be explained through functional shifts deriving from them^9^. In particular, beneficial microbiota in the rhizosphere can elicit Induced Systemic Resistance (ISR) boosting defence against pathogens below and above^15^. Such elicitors include Lipopolysaccharides (LPS), flagellins, non-ribosomal peptides and polyketides, siderophores, or quorum sensing markers, e.g., N-acyl homoserine lactones^15^. Addition of biochar can activate even further by reducing soil density and improving porosity^16,17^. The pores provide microscale microbial habitats, improving composition, diversity, and activity of microbial communities^16,18^.

In grapevine, *Pseudomonas*, *Bacillus*, and *Streptomyces*^19^ were shown to correlate with resistance to root rot. Also, a field study in the Rhine Valley could associate disease outbreak with a collapse of bacterial co-occurrence networks, and depletion of beneficial taxa in the rhizomicrobiome, while GTD-associated fungi started to team up^20^. Although this shows some potential, the grapevine rhizomicrobiome and its role during GTD are not well understood.

In this study, we investigate how activating soil with compost, as microbiome-rich interface^13,14,21^, and biochar, providing more porosity^16,17^, can promote resistance against GTDs. Using an *in-planta* infection assay with *Neofusicoccum parvum*, we combined metagenomics with targeted and untargeted metabolomics to identify the functions and activities of the rhizosphere and endophytic wood communities. To test the mode of action of candidate microbial metabolites, we monitor rapid immune responses in grapevine cell cultures. We found that activated soil limited *N. parvum* spread and enriched microbial functions linked to flagellar assembly, chemotaxis, and the biosynthesis of LPS, terpenoids, and nitrogenous elicitors. Activated soil promotes stilbene accumulation, both in roots and, systemically, in infected trunks. Specific metabolites from this community, such as UDP-N-acetylglucosamine (UDP-GlcNAc), xanthine, cyclic AMP, pipecolic acid (PIP), and squalene trigger a vigorous immune response in grapevine cells, and could contribute to GTD resistance.

## Results

### Soil activation can mitigate *Botryosphaeriaceae* infection and boost induction of defence compounds

We tested whether activating soil with compost, as microbiome-rich interface^13,14,21^, and biochar, providing microscale microbial habitats^16–181816,17^, would reprogram rhizomicrobiome functions and increase grapevine resistance against GTDs probing with *Neofusicoccum parvum* Bt-67, an aggressive fungal strain causing Botryosphaeria dieback. In fact, necrosis scores and abundance of *Botryosphaeriaceae* DNA reported a significantly reduced spread of the pathogen (Fig.1a1-2: Fig.S2). Wood metagenomics supports this conclusion, since proliferation of endophytic *Botryosphaeriaceae* and *Chaetomiaceae* caused by infection was clearly suppressed on activated soil (Fig.1 a3). Among bacteria, *Pseudomonadota*, especially *Enterobacteriaceae* and *Rhizobiaceae* that otherwise disappeared upon infection, persisted, when the soil was activated (Fig.S3b). Likewise, global diversity metrics of the wood microbiome (Fig. S4a-c) showed that the responses to infection were significantly altered on activated soil.

**Fig. 1.**
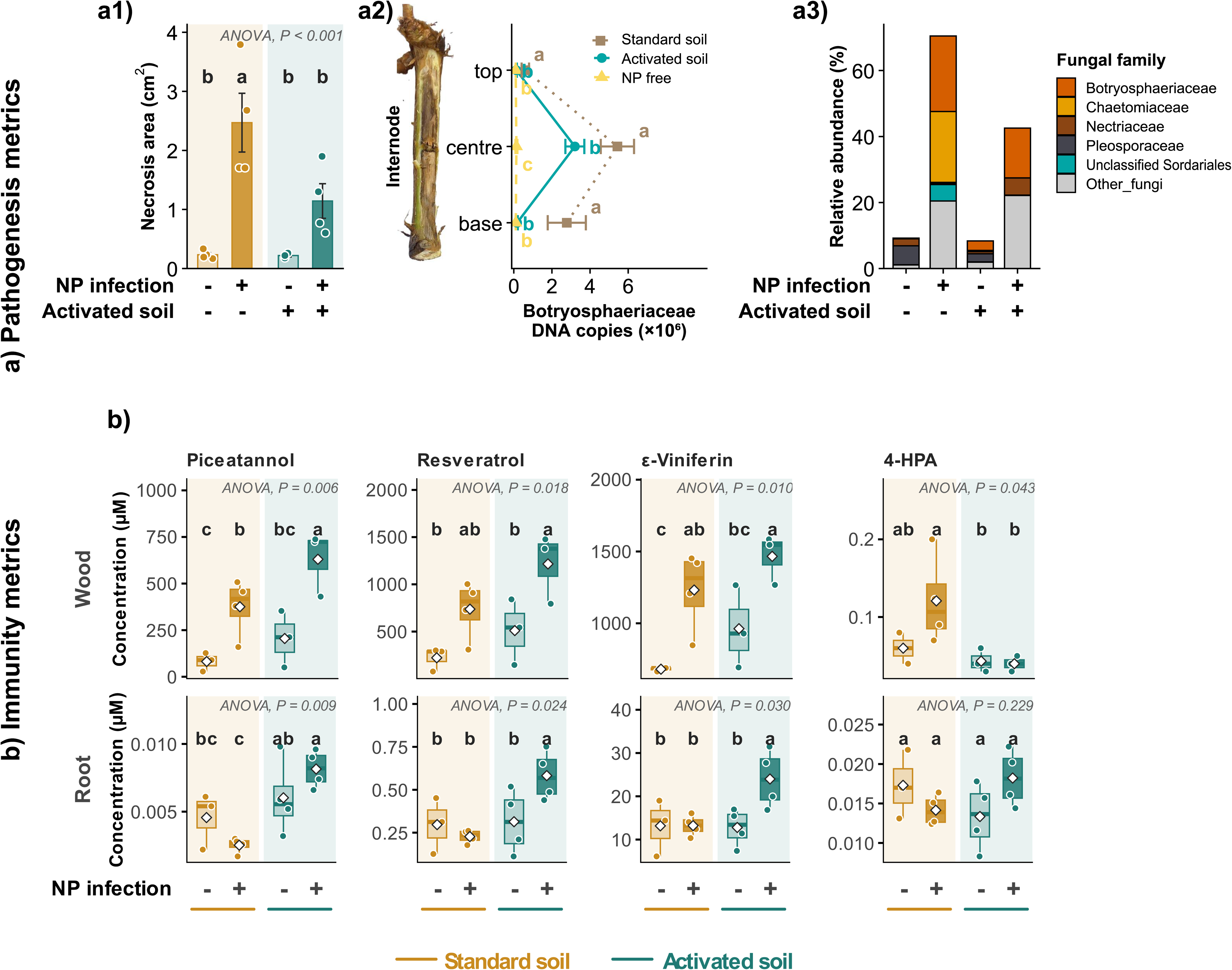
Effect of enriching soil with compost and biochar on the progress of Botryosphaeria-related dieback, and known resistance markers in grapevine. a1_3) represent the Botryosphaeriaceae metrics either as necrosis score at 60 days post infection (a1), Botryosphaeriaceae DNA copies in the infected internodes of Müller-Thurgau plants (a2), or distribution of the main fungal wood endophytes under *Neofusicoccum parvum* Bt-67 infection (a3). b) Immunity-related metabolites. Profiles of stilbene derivatives, and 4-hydroxyphenylacetic acid (4-HPA) in wood and roots after two months of *Neofusicoccum parvum* infection. Different letters refer to different significant levels using Duncan’s test.

Induction of resveratrol, piceatannol, and ɛ-viniferin in the wood as response to infection was amplified on activated soil (Fig.1b). These stilbenes are the central defence compounds, so-called phytoalexins, mediating grapevine resistance to *N. parvum*^4^. Interestingly, the 4-Hydroxyphenylacetic acid (4-HPA), secreted by the fungus to hijack defence^22^, accumulated strongly upon in infected vines in standard soil, but was strongly suppressed on activated soil. Although inoculation was above ground, there was a systemic effect on the root, because, upon infection, the three stilbenes were induced only on activated soil, albeit at lower amplitude compared to the wood (Fig.1b). While the pattern was also seen for 4-HPA, it did not cross the threshold of significance.

### Soil activation alters rhizomicrobiome structure and functions

The activated soil produced distinct shifts in rhizomicrobiome diversity and composition, dominated by prokaryotes (∼95%). Here, the phyla *Bacteroidota*, *Myxococcota, Bacillota, Chloroflexota, Pseudomonadota*, *Planctomycetota,* and *Euryarchaeota* were enriched (Fig.2a; Fig.S3d,e), predicted to rewire microbiome functions. Both, a PCoA based on annotated KEGG Orthologs (KOs), and a PCoA based on taxonomy produce clearly separated clusters for soil type, andup to 3000 KOs were significantly enriched in activated soil (Fig.2b,c; Fig.S5,6).

Mapping the KOs identified by DIAMOND-based homology searches to KEGG pathways revealed a significant enrichment of functions associated with bacterial motility, environmental sensing, and cellular interaction for activated soil. Specifically, KOs assigned to flagellar assembly, bacterial chemotaxis, bacterial secretion, ABC transporters, and two-component signalling were significantly enriched. Furthermore, plant–microbe interactions and host defence, including lipopolysaccharide (LPS) biosynthesis, sesqui- and triterpenoid biosynthesis, and, mildly, and only under infection, biosynthesis of the systemic signal pipecolic acid (PIP), became abundant (Fig.2d). Taxonomic annotation could attribute most of the pathway shifts to the phylum Pseudomonadota (Fig. 2f), particularly for plant–microbe interactions and disease resistance. *Chloroflexota* contributed to KOs for PIP and LPS synthesis, *Bacteroidota* additionally to chemotaxis. *Planctomycetota* and *Pseudomonadota* correlated with sesqui- and triterpenoid biosynthesis, albeit at generally lower abundance (Fig.2f). Instead, primary carbon and amino acid metabolism were depleted (Fig.2d).

**Fig. 2.**
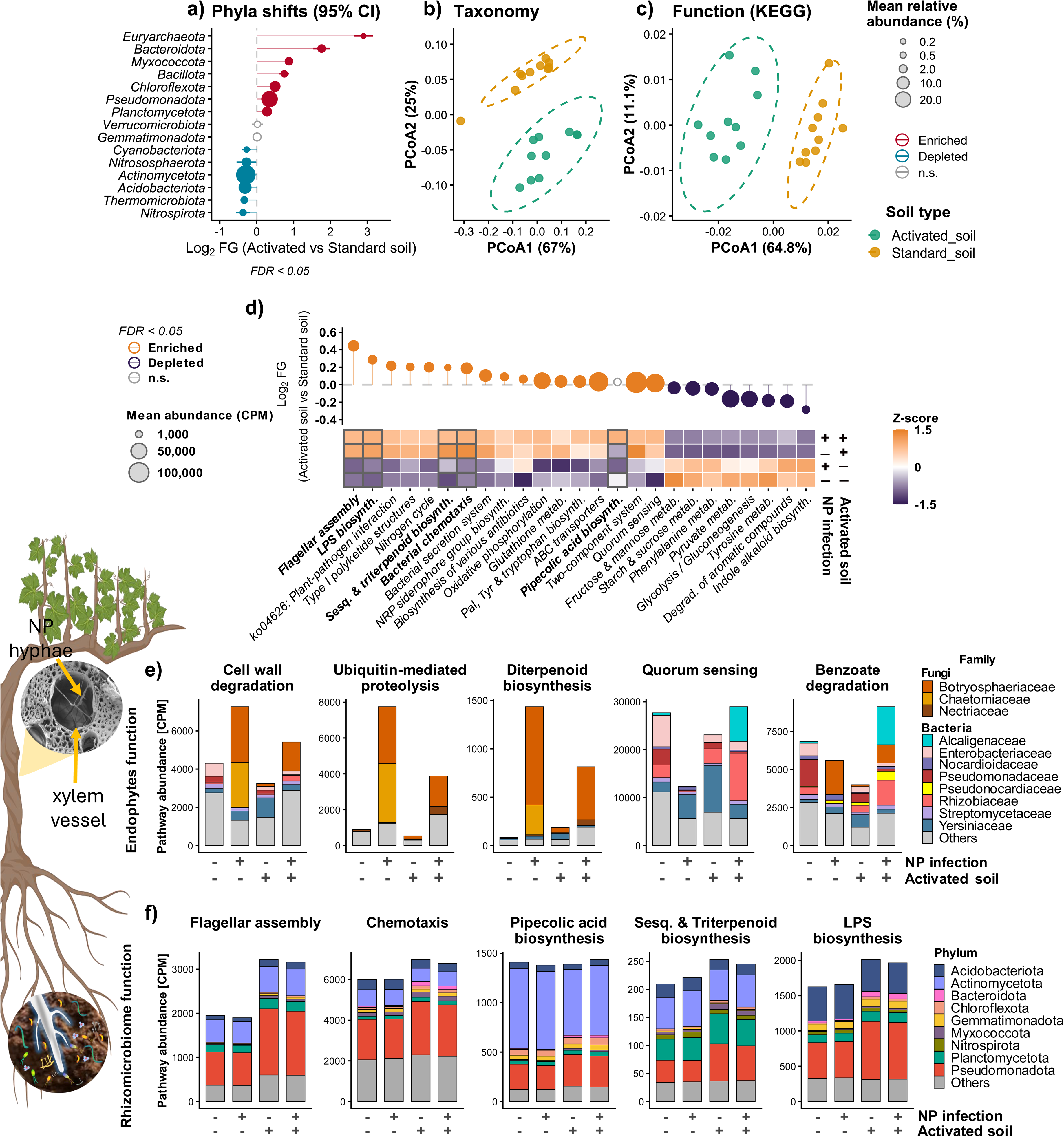
activated soil shifts the taxonomic composition and functional potential of the rhizomicrobiome. (a) Differential abundance of top 15 rhizomicrobiome phyla in activated relative to standard soil (n = 10 metagenomes per soil type) using DESeq2, shown as log₂ fold change with 95% confidence intervals. Filled circles mark phyla with false discovery rate (FDR) < 0.05, and circle size reflects mean relative abundance (%). (b,c) Principal coordinates analysis (PCoA) of Bray-Curtis dissimilarities based on taxonomic composition (b), and based on KEGG functional profiles (c) from the metagenomes. d), Integrated dot-heatmap plot highlighting significantly top enriched KEGG pathways in the rhizomicrobiome. The dot plot (top) compares activated soil to standard soil, where the dot size reflects the pathway intensity as copies per million reads (CPM), the dot color represent the significant strength as FDR, while the heatmap (bottom) displays Z-score of selected pathways across treatments. e,f) Taxonomic contribution to key functional pathways. Bar plots illustrate the abundance (counts per million, CPM) of five pathways of interest at the family level for wood endophytes (d) and the phylum level for the rhizomicrobiome (e).

In wood, functional profiles mainly responded to infection (Fig.S4d). On standard soil, infection came with more cell wall degradation, ubiquitin-mediated proteolysis, and diterpenoid biosynthesis, mainly attributed to *Botryosphaeriaceae* (*N. parvum* family) and *Chaetomiaceae* (Fig.2e). In activated soil, the fungal contribution was reduced. Instead, KOs for quorum sensing and benzoate degradation were induced upon infection, mostly due to bacterial families such as *Alcaligenaceae* and *Rhizobiaceae* (Fig. 2e).

### Metabolic profiles empirically validate rhizomicrobiome functional potential

The KO abundances, inferred from the metagenomes, would need empiric validation by metabolomic analysis of the root-rhizosphere interface. To test whether rhizomicrobiome functions are reflected in the measured metabolomic profiles of the root niche, we analysed the contingency for a shortlist of 15 predominant pathways across integrated metagenomic KOs with KEGG-annotated rhizosphere and root metabolomes using a multi-group chord diagram (Fig. 3a). For the pathways linked to fatty-acids and choline, few of the metabolites found in rhizosphere and root metabolomes were predicted by the metagenome. In contrast, amino acid biosynthesis and purine metabolism were prominent in the metagenome, while the corresponding metabolites were detected, but with low abundance. However, for the remaining 11 pathways, both, metagenomic function and metabolomic validation converged.

**Fig. 3.**
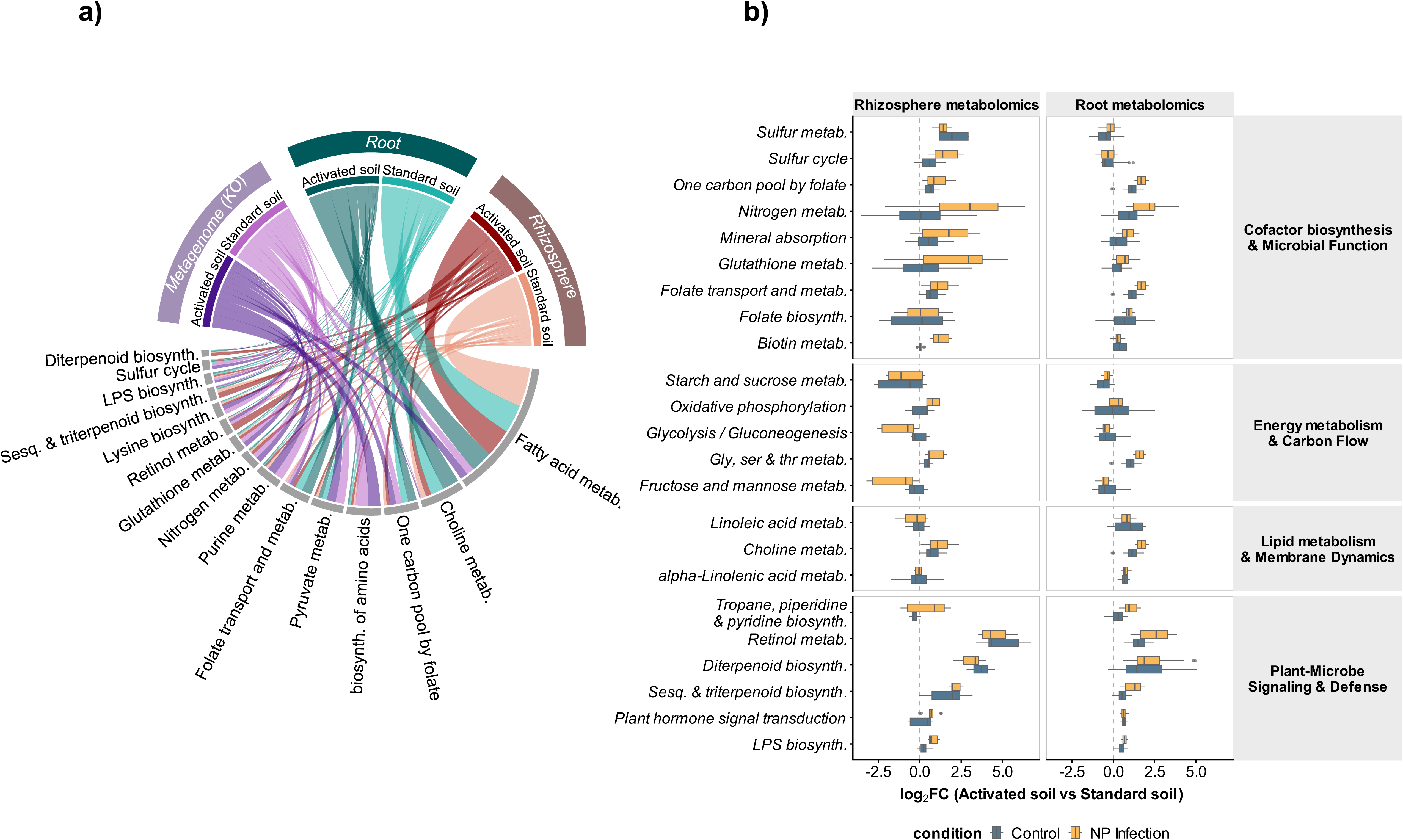
Integrated metagenome–metabolome interactions in the rhizomicrobiome during NP infection. a) Pathway-level overview of rhizosphere, root, and metagenomic KEGG profiles in activated and standard soil. Chord diagram linking the rhizosphere metabolome, the root metabolome, and the metagenome (KEGG pathways from KO annotation) of activated soil (dark shades) and standard soil (light shades) to 15 selected KEGG pathways (grey sectors). Ribbon width shows the relative contribution of a pathway to the profile of that treatment within its layer (square-root-transformed mean value, scaled to 100% per profile. b) Comparative analysis of untargeted metabolomic profiles mapped to KEGG pathways. Box plots illustrates log fold changes (Log_2_FC) of activated soil relative to standard soil in metabolic shifts in the rhizosphere (left) and roots (right) two months post-infection.

Soil activation came with a robust upregulation of sesqui- and triterpenoid biosynthesis across both, rhizosphere and roots, regardless of infection, and matching well with metagenomic connectivity (Fig.2d,f; Fig.3a,b). Also, retinol metabolism and diterpenoid biosynthesis exhibited significant metabolomic enrichment, followed by plant hormone signal transduction. A less salient, but significant microbial footprint was detected for LPS biosynthesis in the activated rhizosphere especially upon infection, consistent with the concomitant enrichment of Gram-negative bacteria (Fig.2a,f).

Pathways linked to nitrogen, glutathione, one-carbon (folate) transport and metabolism pathways were more abundant in activated soil, especially under infection, and were also prominent in the metagenomes (Fig.3a,b). These pathways are essential to the bacterial core machinery, specifically for cofactor biosynthesis and primary metabolism. To see how these shifts were coupled to other pathways, we correlated 152 KEGG pathways functionally annotated from the metagenomes, and validated in the metabolome (Fig.S7). Pathways enriched in activated soil (sesqui- and triterpenoid, LPS, nitrogen, and folate transport and metabolism) were not only positively wired to their metagenomic-assigned KOs but also correlated to KOs regulating energy metabolism, secondary metabolites and antibiotics, and amino acid metabolism pathways, specifically glutathione and aromatic amino acids (Fig.S7).

### Microbial metabolites with plant signalling function are abundant in activated soil under infection

Untargeted metabolomics revealed enrichment of specific microbial metabolites in the rhizosphere of activated soil. Metabolites of sesqui- and triterpenoid biosynthesis were enriched in the rhizosphere relative to roots (Fig.4b), along with their precursors (Fig. 4e). This correlated with elevated abundances of the driving enzymes predicted from the metagenomes, such as *Squalene Synthase* (Fig.4c). Downstream, the triterpenoids oleanolic acid and 18-glycyrrhetinic acid accumulated in the activated rhizosphere, regardless of pathogen pressure, but were found in the root only upon infection (Fig.4b,e). In contrast, asiatic acid and the sesquiterpenoid 3,4-dihydrocadalene were enriched only under infection.

**Fig. 4.**
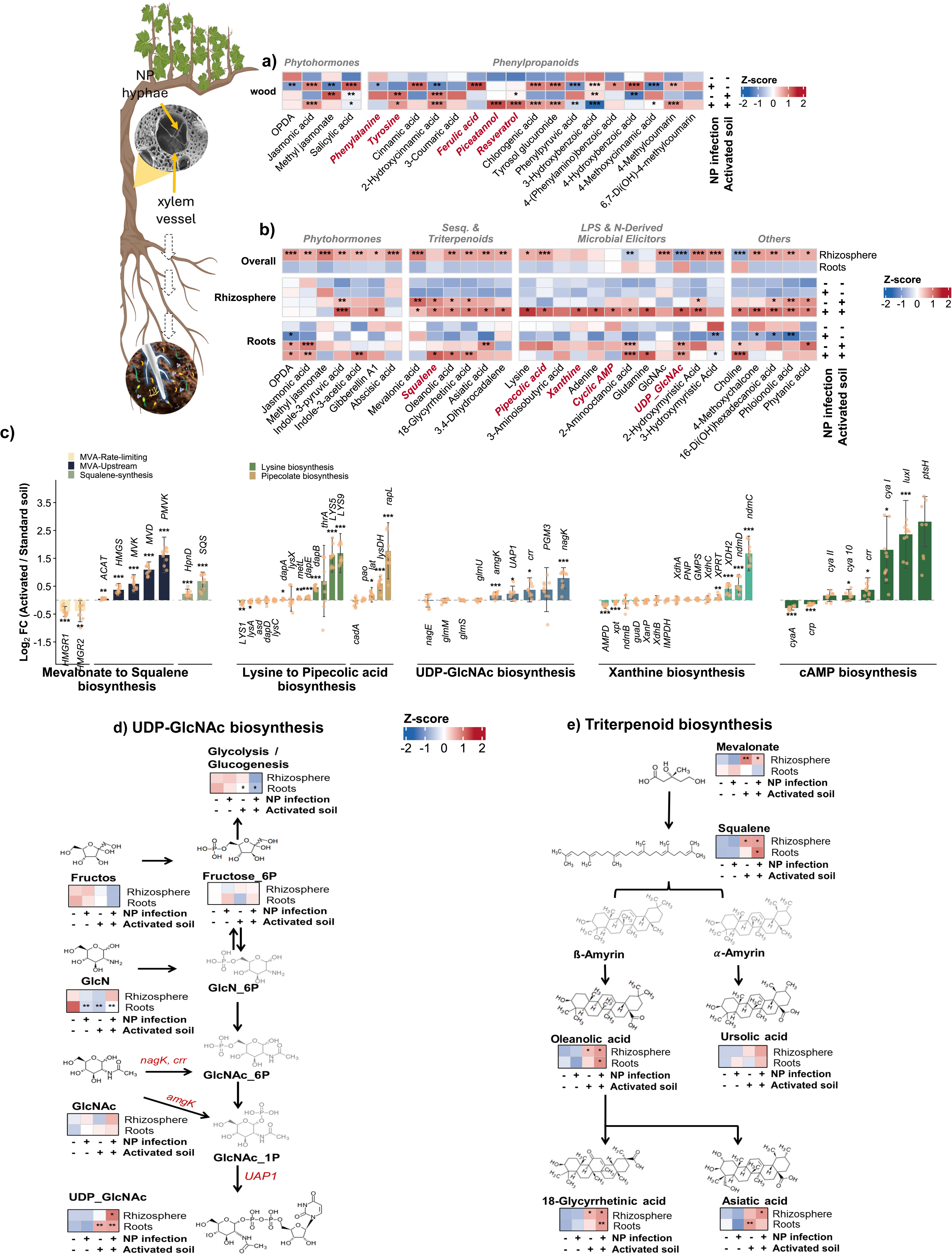
Remarkable shifts in key metabolites identified through untargeted metabolomics and rhizomicrobiome contribution. a,b) Data represent Z-scores across wood (a), and rhizosphere versus root comparisons (**overall**) and within-tissue profiles (b) under the indicated treatments (NP infection, activated soil). **c**) Bar plots show log2 FC of KEGG-annotated genes assigned to the biosynthesis of metabolites of interest, squalene, pipecolic acid, DP-*N*-acetylglucosamine (UDP-GlcNAc), xanthine, and cAMP in activated soil relative to standard soil. **d,e)** Schematic representation of two biosynthetic pathways for UDP-GlcNAc. (**d)** and triterpenoids (e), including the mevalonate-squalene-amyrin backbone.. Red and blue indicate high and low relative abundance, respectively. Red arrows highlight key regulatory genes identified in the metagenomic data (e.g., *nagK*, *crr, amgK, UAP1*). Significant differences are indicated by asterisks: * < 0.05, ** < 0.01, *** < 0.001.

Activated soil was richer in amino acids and peptides, correlating with organic C, N, and humus content (Fig.S8). The N-assimilation marker glutamine, and the nitrogenous metabolites xanthine, adenine, cAMP, as well as pipecolic acid, a regulator of systemic resistance, and its precursor lysine, along with the LPS building blocks UDP-GlcNAc and 2- and 3-hydroxymyristic acid accumulated in the activated rhizosphere under infection (Fig.4b). Again, the metagenome revealed that the responsible enzymes were more abundant as well (Fig.4c). Pathway mapping suggested a shift of carbon from glycolysis toward UDP-GlcNAc and LPS biosynthesis including the core metabolites 2- and 3-hydroxymyristic acid (Fig.4b,d). This shift is consistent with the enrichment of Gram-negative bacteria, particularly *Pseudomonadota* and *Bacteroidota* (Fig.2a,f), and the *lpx* gene family (Fig.S9a).

Of particular physiological relevance are compounds acting as phytohormones, such as the Gibberellin A1, the auxin indole-3-acetic acid (IAA) and its precursor indole-3-pyruvic acid that accumulated in both activated rhizosphere and root under infection (Fig. 4b). Instead, the jasmonates jasmonic acid and its precursor 12-oxo-phytodienoic acid (OPDA) were only found in the root under the same conditions. Instead, abscisic acid was abundant in the rhizosphere but depleted upon activation.

The presence of microbes in the rhizosphere was reflected in metabolic changes in the wood (Fig.4a), separated by a distance of many cm. Significant responses were seen for the phenylpropanoid pathway, including accumulation of tyrosine and 2-hydroxycinnamic acid, and the downstream stilbenes (resveratrol and piceatannol), congruent with the targeted measurements (Fig.1b). Notably, increased accumulation of stilbenes was accompanied by quenching of ferulic acid, the surrender signal triggering the aggressive behaviour in *N. parvum*^3^ (Fig.4a).

### Genome-resolved analysis links defence-related functions to specific taxa in activated soil

To identify the taxa behind the biosynthesis of microbial metabolites enriched in the activated rhizosphere under *N. parvum* infection, we reconstructed 90 metagenome-assembled genomes (MAGs; ≥50% completeness, ≤10% contamination) from the rhizomicrobiome (Fig.5). Consistent with the read-based analysis (Fig.2d,f), MAGs enriched in activated soil carried more genes assigned to motility and sensing (flagellar assembly and chemotaxis) and LPS biosynthesis. A subset of MAGs linked with cAMP biosynthesis, nine of them enriched in activated soil (Fig.5). Although *Actinomycetota* were less abundant in activated soil, they included five enriched MAGs with sensing genes, two of them from *Microbacterium*. LPS biosynthesis linked mainly to MAGs of *Chloroflexota, Bacteroidota, Pseudomonadota, Gemmatimonadota* and *Planctomycetota*. Mevalonate-squalene biosynthesis genes were widespread, but more abundant in activated-soil-enriched MAGs, especially of *Chloroflexota, Myxococcota, and Planctomycetota,* along with archaeal MAGs (*Nitrososphaeraceae*). Xanthine biosynthesis genes were widespread (as also pipecolate), but more common in MAGs of e.g., *Microbacterium* and *Cyclobacteriaceae* (*Bacteroidota*). In fact, several activated-soil-enriched MAGs clustered together in the co-occurrence PCA (Fig.S11) sharing genes for environmental sensing, LPS, xanthine, and cAMP biosynthesis, notably *Chryseolinea* and *Niastella* (*Bacteroidota*), *Promineifilaceae* (*Chloroflexota*), and *Burkholderiales, Dongiaceae* and *Methyloceanibacter* (*Pseudomonadota*). Perception and transport of glutamine, amino-group donor for UDP-GlcNAc biosynthesis, were prominent in activated soil (Fig.S9), specifically in *Alphaproteobacteria* such as MAGs for *Methyloceanibacter* and *Dongiaceae*, while glutathione metabolism was prominent in *Natronosporangium* and several *Pseudomonadota* (Fig.S12). CAZyme clusters, dominated by glycoside hydrolases and glycosyltransferases, were expanded in *Actinomycetota, Bacteroidota, Chloroflexota (Anaerolineae)* and *Myxococcota*, but were sparse in *Thermoleophilia* and *Nitrososphaeria* (Fig.S12).

**Fig. 5.**
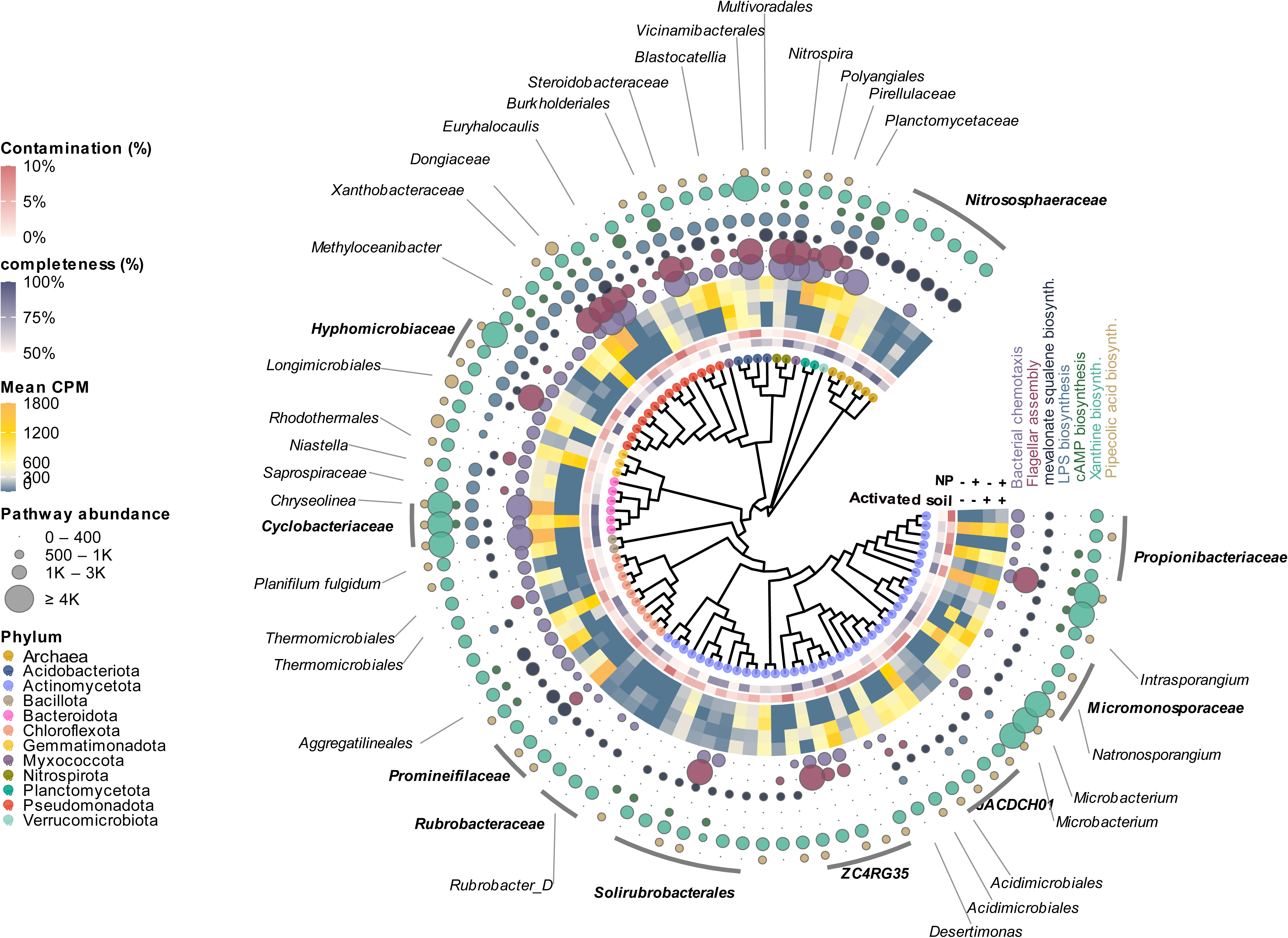
Phylogenetic distribution and functional potential of reconstructed prokaryotic genomes across soil treatments. Maximum-likelihood phylogenetic tree of 90 metagenome-assembled genomes (MAGs) from rhizomicrobiome samples. The inner ring indicates phylum-level taxonomic assignments. The heatmap layer displays MAG abundance across treatments, normalized as counts per million (CPM) reads using MetaWRAP. The outer dot plots represent the functional potential of each MAG, calculated as the sum of KEGG orthologs scores that pass the orthologs thresholds. The outer layer of labels refer to enriched MAGs in the activated soil.

### Functional validation of microbial elicitors from activated for grapevine immunity

To functionally validate a potential elicitation of grapevine immunity by microbial metabolites from the activated rhizosphere, we monitored early defence responses using a grapevine cell system, measuring apoplastic oxidative burst, Ca^+2^-influx, response of microtubules (MTs), and accumulation of defence transcripts for a shortlisted panel of the key metabolites to Squalene, Xanthine, cAMP, and UDP-GlcNAc, along with the known defence regulators pipecolate and flg22.

Apoplastic oxidative burst was induced rapidly (∼25 min) by flg22, while cAMP and xanthine induced a later (∼40 min), but more massive peak. Pipecolate, and UDP-GlcNAc, triggered only modest responses (Fig.6a), also squalene, albeit more rapidly. Calcium influx can be followed, using extracellular alkalinisation as proxy. Here, xanthine and cAMP evoked a rapid and strong response (<10 min), even preceding that of flg22. Interestingly, also squalene produced such a fast effect, but with a lower amplitude (Fig.6b). Since MTs participate in early defence signalling, upstream of gene expression^3,22,23^, we followed their response using the same cell line expressing GFP-tagged tubulin (Fig.6d). Here, we observed rapid elimination of MTs for flg22, xanthine and UDP-GlcNAc, with some delay also for cAMP, i.e. those candidates most efficient in oxidative burst and calcium influx. By contrast, PIP was not effective on MTs (Fig. 6d).

**Fig. 6.**
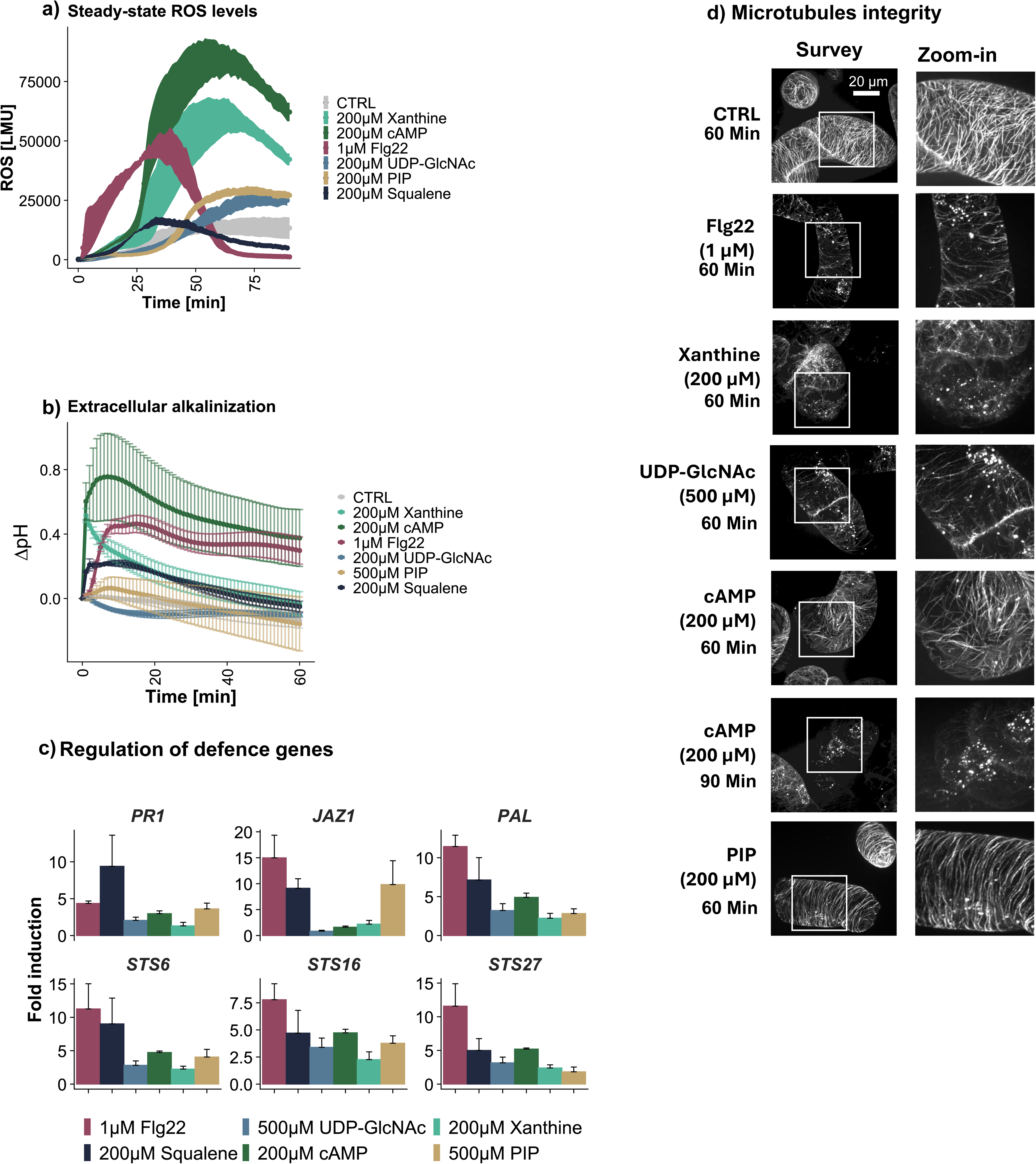
Induction of immune responses in *Vitis* cells by candidate rhizomicrobiome metabolites. **a)** Real-time kinetics of reactive oxygen species (ROS) production in *Vitis rupestris* cell suspensions. Cells were treated with the indicated microbial metabolites: UDP-GlcNAc, xanthine, cAMP, pipecolic acid, or squalene, identified as significantly enriched in the rhizomicrobiome of activated soil treatments during *N. parvum* infection. Treatment with 1 µM Flg22 served as a marker for enriched flagellar assembly in rhizomicrobiome of activated soil and a positive control for pattern-triggered immunity (PTI) elicitation. ROS levels are expressed as luminescence units (LMU) over a 90-minute time course. **b)** activation of Ca^+2^ channels under different treatments as indicated by the alkalinization of the extracellular medium. **c)** activity of defence PTI-marker genes in Vitis cell culture after 1 hr of treatments. d) Representative cells of *V. rupestris* GFP-tub6 illustrating the effect of different treatments on the microtubules integrity. at least 25 individual cells from 3 independent biological replicates were monitored to study the microtubules integrity.

Downstream of these early responses, genes for defence signalling (*JAZ1, PR1*) and phytoalexin biosynthesis (*PAL*, and *STS*, genes mediating resveratrol, piceatannol and viniferin biosynthesis) are activated. While the entire set of elicitors was effective (Fig. 6c), flg22 and squalene were clearly standing out. However, *JAZ1* was stronger induced by flg22, *PR1* by squalene (to a lower extent also by cAMP). Interestingly, pipecolate induced a substantial response of *JAZ1*. While *JAZ1* is a marker for basal immunity, *PR1* reports salicylate-dependent HR, indicating that different metabolites activate different levels of innate immunity.

## Discussion

In the current study we explored the potential of soil activation as therapeutic option for GTDs, alternatively to time-consuming resilience breeding. Using the disease model *Neofusicoccum parvum*, we demonstrate that the strategy is effective (Fig. 1a), linked with shifted functionality of the rhizomicrobiome (Fig. 2d, Fig. 3), and modulation of plant immunity by specific metabolites (Fig. 6). So far, plant-microbiome research has focussed on short-lived annuals, such as *Arabidopsis*^24,25^, while perennials ^24,25^ as grapevines^3,22^ have remained poorly studied. Since GTDs are conditional diseases, depending on the stress status of the host^3,22^ priming systemic resistance by rhizomicrobiome activation harbours considerable potential for sustainable viticulture. However, our findings also allow for mechanistic insight into different facets of beneficial interactions. Principally, the microbiome might provide a generic support by supplying limiting metabolites (1), it might activate immunity through elicitation (2), it might amplify or induce events in immunity signalling (3), or it might intercept manipulative signals of the pathogen (4). We find evidence for all four modes of actions:

1. Activated soil is richer in N and organic C linked with higher amino-acid content (Fig.S8a,b). Soil activation comes with elevated levels of glutamine in the root niche under infection (Fig. 4b). The abundance of glutamine perception and transport genes (Fig.S9b), particularly *Pseudomonadota* MAGs (Fig.S12) supports a scenario, where the plant secretes glutamine as chemotactic attractant, as shown for *Pseudomonas protegens*^26^. As amino-group donor for UDP-GlcNAc and xanthine biosynthesis, glutamine enrichment alongside lower glycolysis metabolites (Fig.4d) suggests a carbon shift towards UDP-GlcNAc and LPS biosynthesis, consistent with lower numbers of CAZyme clusters Glycoside Hydrolases and Glycosyltransferases in these MAGs (Fig.S12). To test this further, we are currently following, how N-supply, especially through ammonium, can suppress necrosis.
2. Activated soil fostered Gram-negative bacteria, notably *Bacteroidota, Pseudomonadota, Myxococcota* and *Planctomycetota* (Fig.2a), linked with stimulated motility, flagellar assembly, and both, LPS and sesqui- and triterpenoid biosynthesis, for gene and metabolite levels (Fig.2d,f; Fig.3; Fig.S9a). These functions were tied to specific MAGs enriched in activated soil that shared similar functional and abundance profiles, e.g., *Chryseolinea, Niastella, Promineifilaceae, Dongiaceae,* and *Methyloceanibacter* (Fig.5; Fig.S11). Flagellin is a potent activator of basal immunity in grapevine cells (Fig. 6a, b) inducing *STS* transcripts (Fig. 6c) followed by accumulation of stilbenes, the major phytoalexins of grapevine (Fig. 1b). The induction of the jasmonate response regulator *JAZ1* (Fig. 6c) reports jasmonates. Those are, indeed, seen to accumulate in roots grown in activated soil (Fig. 4b), consistent with previous findings that flg22 specifically induces jasmonates in grapevine cells^27^. A similar scenario can be demonstrated for LPS, where the building blocks as well as several of the respective biosynthesis genes are enriched (Fig.4c; Fig.S9a). Also, LPS has been shown to stimulate basal immunity in grapevine, and the Gram-negative bacterium *Xylella fastidiosa*, causative agent of Pierce Disease, needs to mask this elicitor by extensive O-glycosylation in order to infect efficiently^28^. A third example for this mode of action would be squalene and its derivative glycyrrhetinic acid (Fig. 4e). The latter is not only the active ingredient in liquorice extract, a traditional biocontrol stimulant for plant immunity^29^, but also acts through stimulation of the membrane located NADPH oxidase Respiratory burst oxidase Homologue (RboH), a central input for stress signalling^30^. While the rhizomicrobial genes downstream of squalene are missing, although downstream triterpenoids were present, particularly in infected roots (Fig.4b,e), they seem to be executed by the plant. In fact, squalene cyclization to amyrins is typically plant-encoded^31,32^. Even squalene can induce phytoalexins genes (*PAL, STS*), and basal immunity reported by (*JAZ1*, Ca^+2^ influx (Fig.6b,c).
3. While a role for flagellin and LPS would be expected from previous research, our data also identified novel signals. The potent effects of cAMP (Fig. 6) was not expected. The effect of this second messenger could be assigned to the gating of specific calcium channels^33,34^. These channels were recently shown to mediate ABA signalling^35^. Interestingly, ABA was depleted from the rhizosphere by soil activation (Fig. 4b), although it is essential for efficient defence. By providing a signal acting downstream of ABA, the rhizomicrobiome can compensate for the absence of the hormone itself. A similar conclusion can be inferred for xanthine that can be converted by xanthin oxidase to generate superoxide in the presence of NADH. Loss-of-function mutants in this gene become susceptible to Powdery Mildew^36^. During defence, superoxide is generated by the membrane located NADPH oxidase Respiratory burst oxidase Homologue. Again, the bacteria provide a metabolite that can convey a downstream signal.
4. *N. parvum* secretes the auxin mimic 4-HPA to hijack accumulation of piceatannol, a stilbene specifically formed in response to fungal infection^22^. The activated rhizosphere can intercept this manipulative signal, although the infection site is aboveground (Fig. 1b). Instead, the accumulation of protective stilbenes persists and is even amplified. Interestingly, ferulic acid, the plant “surrender signal”^3^, was also significantly quenched under low 4-HPA and high bioactive stilbenes biosynthesis (Fig.1b; Fig.4a), suggesting a channelling of phenylpropanoid flux towards bioactive stilbenes: a behaviour was seen in resistant grapevine against Botryosphaeria dieback^4^. The systemic effect also works in the opposite direction – on activated soil, stilbenes are stimulated in the root as well, however, depending on infection in the trunk a long distance away. The systemic effects might be linked with modulation of phytohormone levels – the rhizosphere provides the auxin precursor indole-3-pyruvic acid, accompanied by more indole-3-acetic acid in the roots (Fig. 4b). Also, the jasmonates OPDA, and jasmonic acid accumulate in the root upon soil activation. To what extent pipecolic acid, a signal precursor in Systemic Acquired Resistance^37^ predicted by the pathways in activated soil (Fig. 4c) is involved, remains to be tested with other models, since a cellular model can only reflect the local aspects of systemic signalling.

### Outlook

This study identified microbiome functions that promote plant resistance against GTDs and identified different and concurrent modes of action. The interactions with bacteria in the rhizosphere modify the interaction with the pathogenic fungus in the aboveground wood. How this systemic effect is achieved remains an open question. Irrespective of the answer, field-trial validation of these functions and the responsive taxa is needed. Establishing a synthetic community (SynCom) assembled from taxa enriched in activated soil (e.g., *Chryseolinea, Niastella, Methyloceanibacter, Dongiaceae* (NR_11) and *Microbacterium*) might be a targeted strategy for steering beneficial taxa to control GTDs, even if it reproduces the benefits of the native rhizomicrobiome only partially^38^.

## Methodology

### *In planta* infection assay

was conducted using woody cuttings of Vitis vinifera ssp. vinifera cv. Müller-Thurgau containing three buds, which were collected during winter pruning from one-year-old canes. The cuttings were planted in a 1:1 (peatmoss:perlite substrate and cultivated as potted plants in the greenhouse of the Botanical Garden at KIT. After two months of successful cultivation with standard root and foliar systems, the plants were transplanted into pots containing either standard vineyard soil (collected from a vineyard in Rauenberg, Germany) or an enriched soil mixture consisting of vineyard soil, compost (Ziegler, ProNatur), and biochar (Type C-H, minusCO2, Carbonauten GmbH) at a ratio of 75:23.5:1.5 (v/v/v). After four weeks of transplantation, eight plants per soil treatment were carefully uprooted to assess root architecture using the WinRHIZO Pro root scanning system (Regent Instruments Inc., Québec, Canada). In parallel, ten plants per soil treatment were inoculated on 1 June 2023 with 10-day-old mycelia of *Neofusicoccum parvum* Bt-67 grown on PDA medium (all experimental scheme is represented in Fig.S1). Inoculation was performed in the middle of the one-year-old internode as previously described^4^. The infection progress was evaluated as necrosis area at 30- and 60-days post inoculation (dpi) using ImageJ software. In addition, DNA was extracted along the internodes and amplified using Botryosphaeriaceae ITS1 primers were used to assess fungal spread within the vines, following an established protocol^22^.

### DNA extraction, libraries preparation and sequencing

At 60 dpi, rhizomicrobiome DNA was extracted using NucleoMag® DNA Microbiome kit following the manufacturer protocol, a magnetic bead-based kit from MACHEREY-NAGEL GmbH & Co (Düren, Germany). Wood endophytes DNA was extracted using CTAB-based protocol ^4^. Metagenomic libraries were prepared using the NEBNext® Ultra™ II DNA Library Prep Kit for Illumina (New England Biolabs, Berlin, Germany). Metagenomic DNA was first fragmented for 8 min by Ultra II FS enzyme Mix to get 300-700 bp fragments. Fragmented DNA was subsequently ligated to Illumina adapters for 15 min. The adapter-ligated DNA fragments were then cleaned up using 0.77x AMPure XP beads (Beckman Coulter, Krefeld, Germany) to selectively retain fragments within 300–600 bp. The purified libraries were indexed with NEBNext^®^ Multiplex Oligos for Illumina^®^, followed by an additional AMPure XP bead clean-up step. Sequencing was performed in-house on an Illumina NextSeq 1000 platform using two P2 XLEAP-SBS reagent kits for 600 cycles. Approximately 30 million paired-end reads (2 × 300 bp) were generated per rhizomicrobiome sample, whereas 70 million paired-end reads were allocated per wood metagenome to achieve reliable coverage in the presence of dominant host-derived DNA.

### Metagenomics analysis

The quality of shotgun paired-end reads of rhizomicrobiome and wood metagenomes was assessed using FASTQC^39^. Illumina adapters and low-quality reads were trimmed using Timmomatic^40^ v0.39, Cutadapt^41^ v1.18, and BBDuk^42^ v38.73. To remove host genome from the wood metagenomes, the grapevine genome was indexed first using bowtie2-build function, and then used to map the quality-filtered reads using Bowtie2^43^. Only paired-end reads for which neither mate aligned to the indexed grapevine genome were considered as microbiome reads^44^, and sorted separately per sample and switched back to fastq format using Samtools^45^. High quality trimmed reads of both rhizomicrobiome and microbiome-filtered reads of wood metagenomes were then assembled using MEGAHIT^46^ v1.2.9 with iterative k-mer sizes ranging from 27 to 127. After assembly, the resulting contigs were annotated using SqueezeMeta pipeline^47^ v1.6.5. Briefly, Prodigal^48^ was implemented for Open Reading Frame (ORF) detection, followed by homology searches using DIAMOND^49^ against taxonomic (NCBI nr)^50^ and functional EGGNOG^51^, KEGG^52^ databases. Additional homology searches against the Pfam database^53^ were conducted using HMMER3^54^. Genes identified through DIAMOND homology searches against NCBI nr database were taxonomically assigned at multiple taxonomic ranks using the Last Common Ancestor (LCA) algorithm^47^ with an e-value cutoff of 1e^-03^. After removal of grapevine-derived reads, raw reads were mapped to assembled contigs using Bowtie2 to estimate genes coverage and abundance. Pathway abundances, summed as counts per million (CPM), were then aggregated per phylum by combining the KO and LCA assignments of each ORF using using SQMtools^55^, and visualized with ggplot2^56^

Diversity metrics, either α-diversity (Shannon index) and β-diversity, were computed using R packages Vegan^57^, and Phyloseq^58^, with community separations visualized via Principal Coordinates Analysis (PCoA) based on Bray–Curtis dissimilarities using ggplot2^56^. Differential abundance for top 15 phyla per soil type as well as reconstructed MAGs was determined using DESeq2^59^, with *p-*values adjusted for multiple testing using the false discovery rate (FDR) to assess the significance of taxonomic shifts.

### MAGs analysis

Contigs were clustered into bins using MetaBAT^60^ v.2.12.1, MaxBin^61^ v.2.2.7, and covariance-based binners, CONCOCT^62^ v.1.0.0, and SemiBin2^63^ v.2.2.0. Resulting bins were refined using MetaWRAP pipeline^64^ v.1.3.2. The bins quality was evaluated using CheckM2^65^ v.1.0.12 to filter out bins with >50% completion and <10% contamination, and further dereplicated using DRep^66^ tool. The dereplication process revealed 90 metagenome-assembled genomes (MAGs). The abundance of the dereplicated MAGs was then evaluated across samples using quant_bins module in MetaWRAP pipeline. Taxonomic assignment for MAGs was carried out using GTDB-Tk^67^ v.2.6.1. Here, classify_wf module used pplacer^68^ to place MAGs in their corresponding clades, and FastANI^69^ to resolve species-level assignments, and Relative Evolutionary Divergence (RED) to assign consistent taxonomic ranks. Functional annotation of MAGs was performed by running Homology searches with DIAMOND^49^ against EGGNOG^51^, KEGG^52^, and CAZy^70^ databases. The resulting phylogenetic tree of MAGs, from GTDB-Tk based on maximum-likelihood, was visualized and annotated with MAGs features using the R packages ggplot2^56^, ggtree^71^, ggtreeExtra^72^, treeio^73^, and ape^74^.

### Metabolomics

Targeted and untargeted metabolomics analyses were performed by Creative Proteomics (NY, USA). For targeted metabolomics, samples were ground, extracted twice with 80% methanol, sonicated, and centrifuged, and the supernatants were mixed with the internal standard. Five μL aliquots of the resulting sample and standard solutions were injected onto a C18 UPLC column for LC–MRM/MS analysis with negative-ion detection. For untargeted metabolomics, samples were homogenized twice by bead milling at 65 Hz for 180 s and sonicated for 30 min at 4 °C, followed by incubation at −20 °C for 1 h. Samples were then centrifuged, and 200 μl of supernatant was spiked with 5 μl of DL-o-chlorophenylalanine (0.14 mg ml⁻¹) and filtered through a 0.22 μm membrane. Samples were analyzed by UPLC–HRMS using a Waters T3 column with a water/acetonitrile gradient containing 0.05% formic acid, coupled to a Q Exactive Plus mass spectrometer equipped with a heated ESI source operated in both positive- and negative-ion modes. The untargeted metabolites were annotated against the KEGG database and calculating pathway activity as summed intensity of annotated metabolites per pathway using KEGGREST R package^75^. Selected metabolic pathways and metabolites were then visualized using ggplot2 package^56^ for box plots and ComplexHeatmap package^76^ for heatmaps in across different samples.

### Integrative pathway-level visualization of metabolomic and metagenomic profiles

KEGG pathway profiles from three data layers (rhizosphere metabolome, root metabolome and shotgun metagenome) were integrated in a multi-group chord diagram using the R package circlize^77^. Metagenomic pathway abundance was obtained by aggregating KEGG Orthology (KO) annotations to pathways and expressing them as summed CPM. For each layer, values were averaged across 10 biological replicates per soil treatment (Activated soil and Standard soil). The analysis was restricted to selected 15 pathways as a priori and detected in all three layers. For each layer (rhizosphere metabolome, root metabolome, metagenome) and soil treatment, pathway values were averaged across replicates (n = [X]), square-root transformed, and scaled to 100 across the 15 pathways shown, so that each of the six profiles has equal total weight. Ribbon width represents this scaled value, where the sector size of a pathway is the sum of its six ribbons, and pathways are ordered accordingly. Because values are relative within a profile and restricted to the selected pathways, the diagram shows composition and not absolute abundance.

### Immunity kinetics

#### ROS measurements

real-time ROS levels were detected using chemiluminescence assay with L-012 and Horseradish peroxidase (HRP)^78^ with modifications. Five-d-old suspension cells of *Vitis rupestris* were washed twice with 2.5 mM 2-(N-morpholino) ethanesulfonic acid (MES) buffer, and incubated in the same buffer for 30 min for pre-adaptation. The cells were then transferred to a 96 well-plate (60 µl of cells per well) before adding the luminescence probe (20 µl) and independently treated the following microbial elicitors: 1µM Flg22, 200 µM cyclic AMP, 200 µM Xanthine, 500 µM UDP_GlcNAc, 500 µM Pip, and 200 µM Squalene. Real-time ROS signal was detected as photon emissions at 60-second intervals using Spark® Microplate Reader (Tecan GmbH, Grödig, Austria). To maintain nutrients and oxygen availability, and avoid cells sedimentations, the *Vitis* cells were shaken at 200 rpm for 10 seconds every minute using the loop function of the microplate reader.

#### Ca^+2^ channels activity

Extracellular alkalinization was measured as a marker for the defence-related opening of Ca^+2^ influx channels. Changes in the extracellular pH were measured by a pH meter (Schott handylab, pH12), equipped with a digital memory recorder, and displaying pH values at 1-second intervals^79^. Before treatments, 4-ml of *V. rupestris* suspension cells were pre-adapted on orbital shaker and the pH electrodes for 30 min before adding the microbial elicitors

#### Live-cell imaging of microtubules

The microtubules marker line AtTub6-GFP in *V. rupestris* suspension cells^80^ was used to monitor the microtubules integrity in response to the different microbial elicitors. Cortical microtubules integrity was monitored in 5-d-old GFP-tagged Vitis cells by spinning disc confocal laser scanning microscopy with an AxioObserver Z1 (Zeiss), while applying confocal z-stacks function^3^. In addition, at least 25 individual cells from 3 independent biological replicates were monitored to study the microtubules integrity. Captured cells were then processed using the ZEN software (Zeiss).

#### RNA extraction and qPCR

To address whether the candidate microbial elicitors could further regulate genes regulating plant immunity, especially stilbenes biosynthesis as resistance markers against trunk diseases^4^, V. *rupestris* cells were collected after 1-hr treatment of the microbial elicitors, and immediately frozen in liquid nitrogen. Total RNA was extracted using NucleoSpin RNA extraction kit (MACHEREY-NAGEL GmbH & Co, Düren, Germany). One µg of total RNA was then used for cDNA synthesis by incubating first with oligo(dT) primers, followed by reverse transcriptase, M-MuLV (New England Biolabs) in presence of RNase inhibitor. Transcripts of defence genes were evaluated using qPCR with CFX-PCR system (BioRad), and the corresponding primers, Table_S1. EF-1α was served as a reference gene to calculate transcripts fold inductions by the 2^−ΔΔ*C*t^ method^81^.

---

**Fig. S1.**
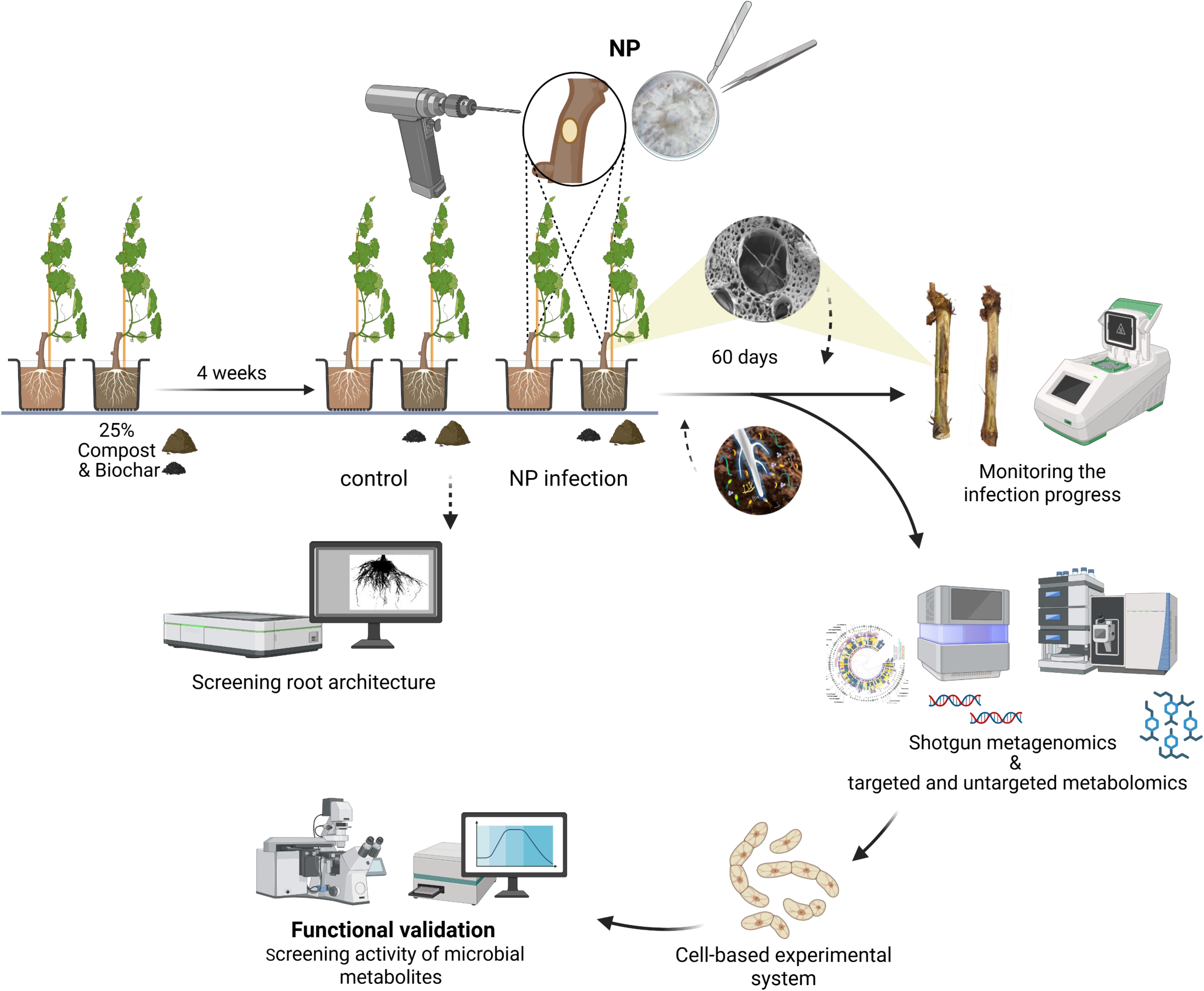
Schematic representation of the experimental design. Müller-Thurgau grapevine cuttings were rooted and established for three months prior to transplantation into pots containing either standard organic vineyard soil or activated soil (soil mixture amended with compost and biochar (75%:23.5%:1.5% w/w). One month post-transplantation, root architecture was characterized using WinRhizo imaging, followed by inoculation of the internodes with *N. parvum*. Two months post-infection, disease spread was quantified via necrosis scoring and fungal DNA quantification. Harvested wood, root, and rhizosphere samples were subjected to integrated multi-omics analysis (shotgun metagenomics and untargeted metabolomics). Candidate metabolites were subsequently validated using Vitis cell suspension cultures to monitor immune responses, including real-time reactive oxygen species (ROS) production, Ca^+2^ channel activity, cytoskeleton remodeling, cell viability, and defense-related gene expression.

**Fig. S2.**
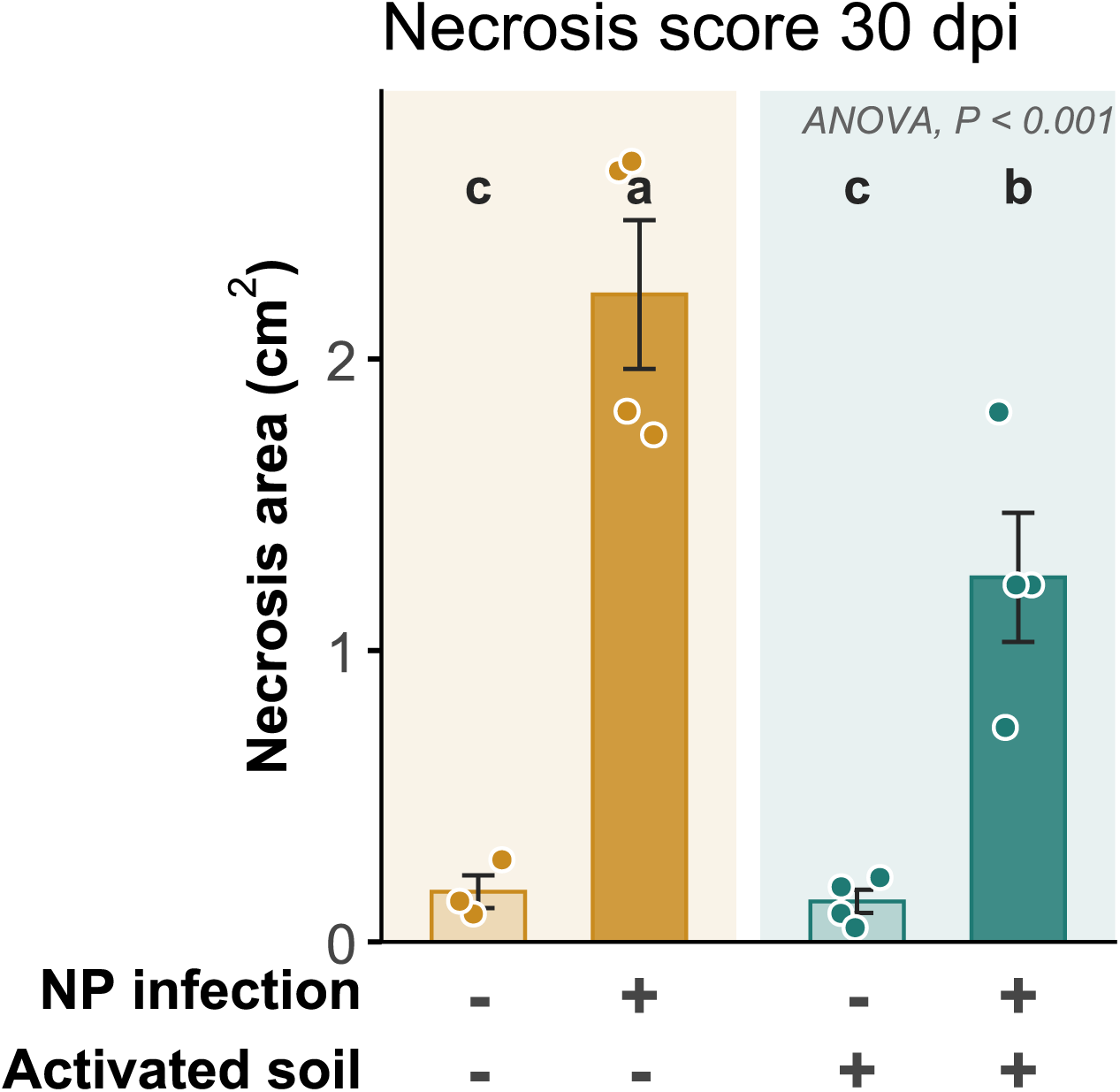
Effect of enriching soil with compost and biochar on the progress of necrosis driven by Neofusicoccum parvum Bt-67 after 30 days post infection, Different letters refer to different significant levels using Duncan’s test.

**Fig. S3.**
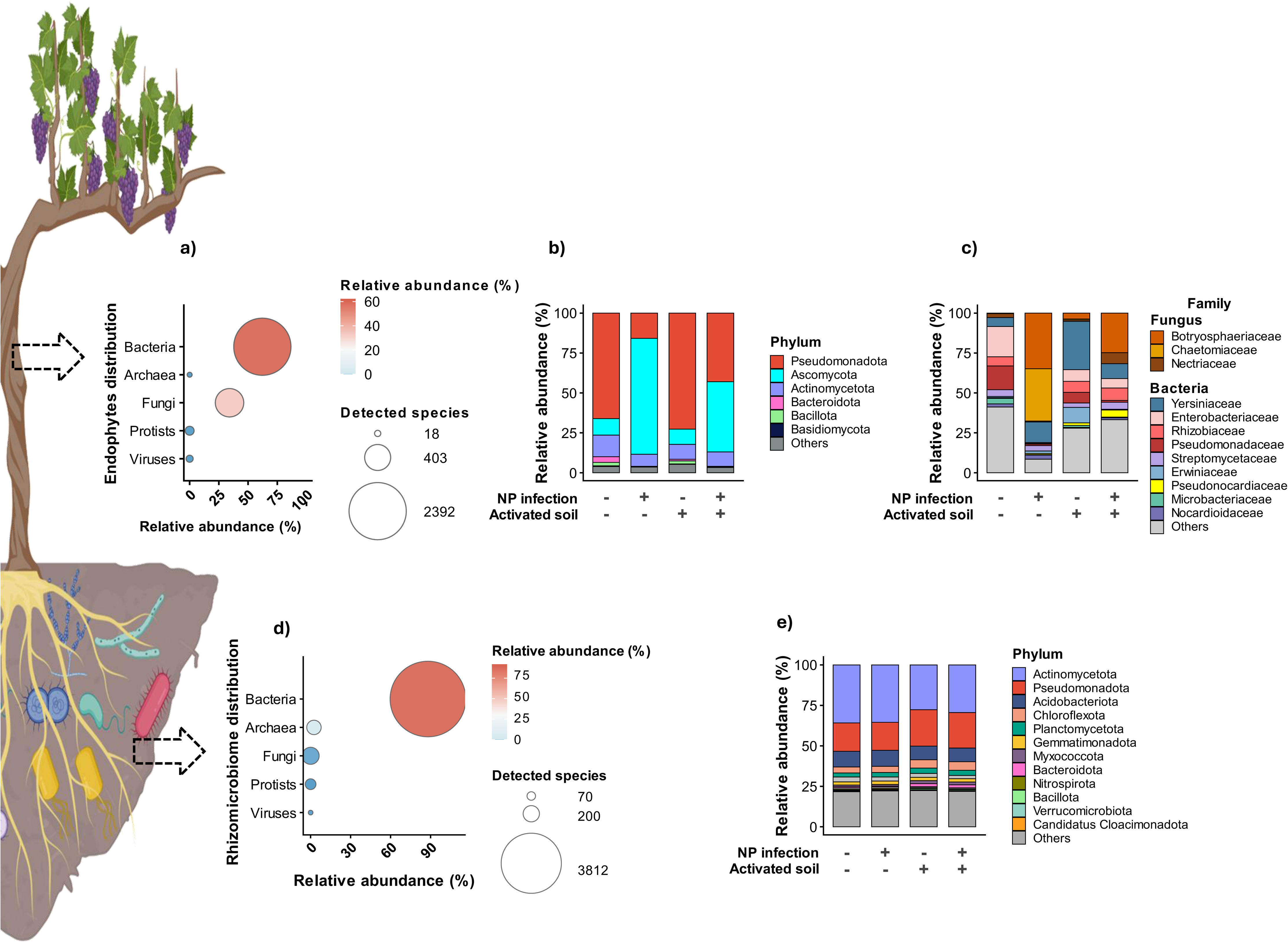
Broad taxonomic structure of the wood endophytic community and rhizomicrobiome. a, c, Relative abundance and richness of major microbial domains. Bubble plots show the relative abundance (x-axis) and number of detected species (bubble size) for Bacteria, Archaea, Fungi, Protists, and Viruses in the wood endosphere (a) and rhizomicrobiome (d). Bubble color indicates relative abundance. **b, c, e,** Taxonomic composition at the phylum level. Stacked bar plots show the relative abundance (%) of microbial phyla across soil treatments and *N. parvum* infection status in the wood endosphere at phylum level (b), family level (c), and rhizomicrobiome at phylum level (e). Treatments comprise standard soil and activated soil with samples collected at 60 days post-infection.

**Fig. S4.**
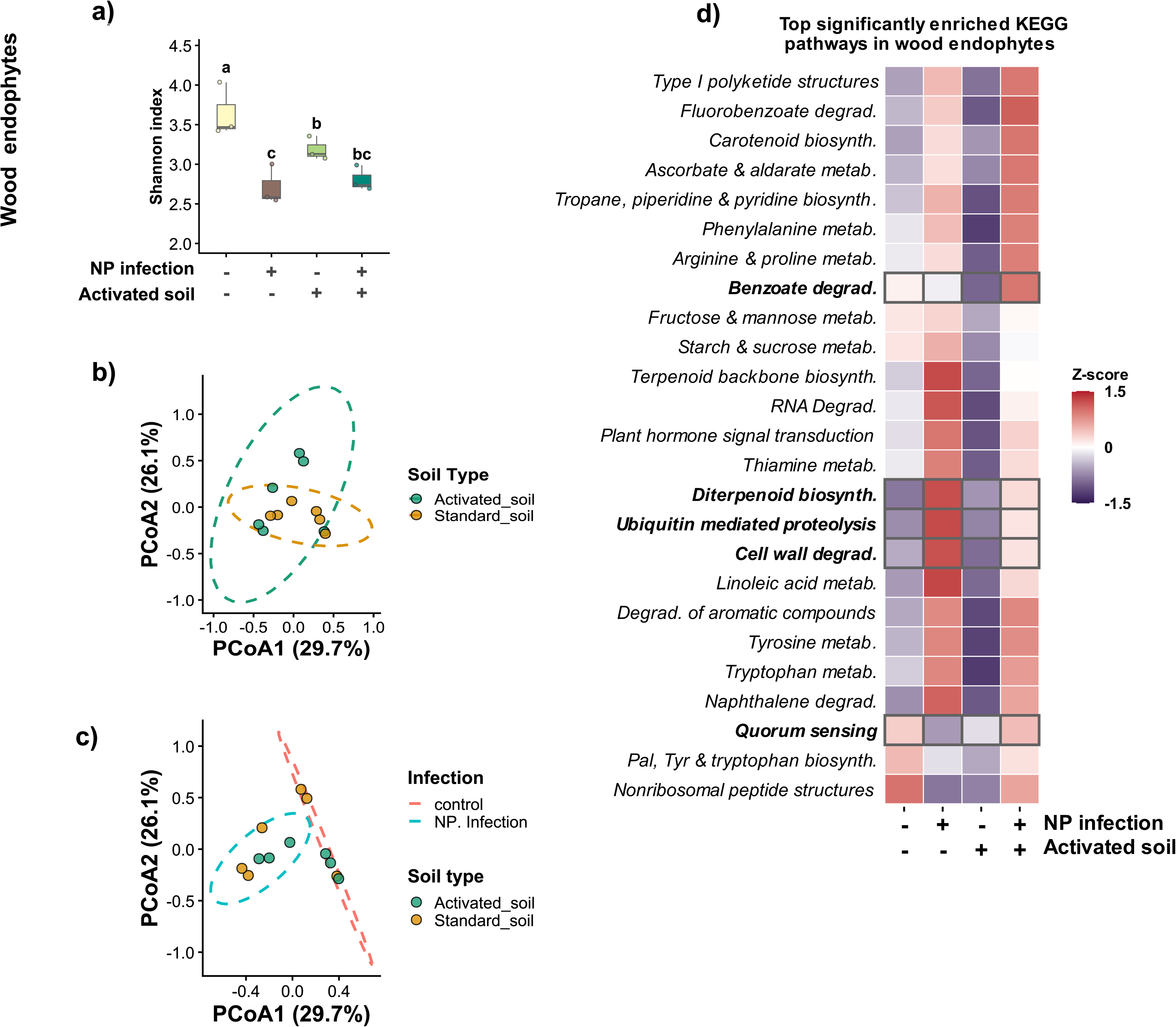
Diversity metrics and functional contribution of wood endophytes. **a**) represent alpha diversity for wood endophytes based on Shannon index under different treatments. Different letters refer to different significant levels using Duncan’s test. **b,c)** Beta-diversity metrics were calculated using Bray-Curtis distances either based on (standard soil vs mixed soil) in **b** or based on infection (**c**). **d)** Heatmap showing the distribution of top significantly enriched KEGG pathways within wood endophytes 60 days post-infection (dpi) in vines grown in standard soil as compared to vines grown in activated soil. The colorcode displays Z-score of selected pathways across treatments

**Fig. S5.**
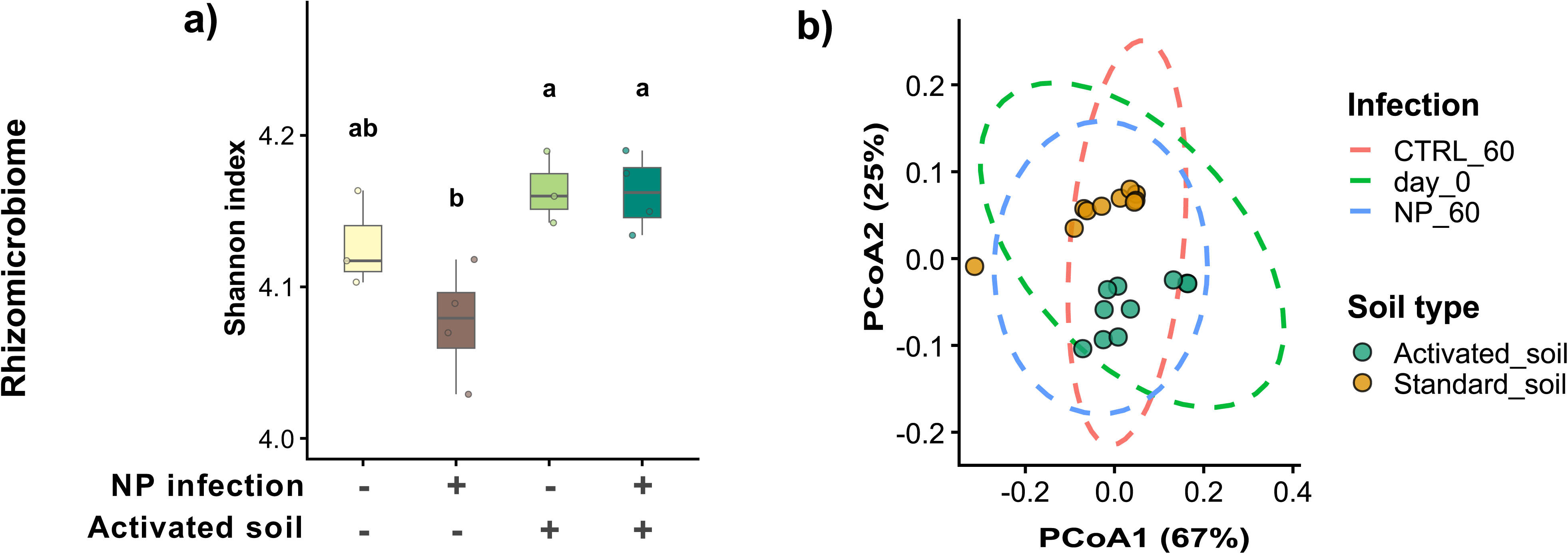
Diversity metrics for the rhizomicrobiome. **a**) represent alpha diversity for rhizomicrobiome based on Shannon index under different treatments. Beta-diversity metrics were calculated using Bray-Curtis distances based on infection (**b**). Different letters refer to different significant levels using Duncan’s test.

**Fig. S6.**
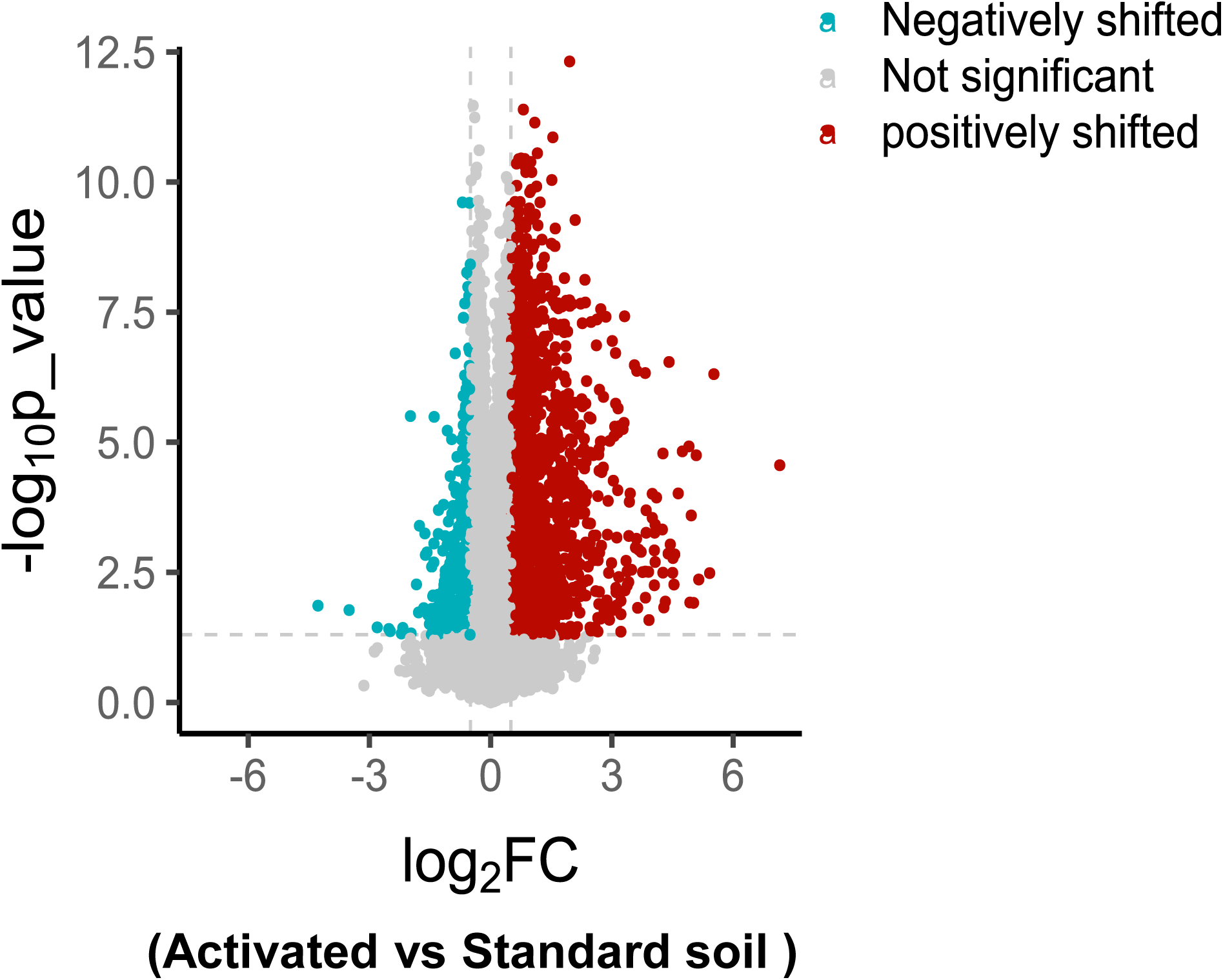
Volcano plot illustrating the differential abundance of KEGG Orthologs in activated soil relative to standard soil. The x-axis represents the log fold change (log_2_FC), and the y-axis represents statistical significance (–log_10_ P-value). Red and blue points indicate significantly positively and negatively shifted functions, respectively (P < 0.05), while grey points indicate non-significant shifts.

**Fig. S7.**
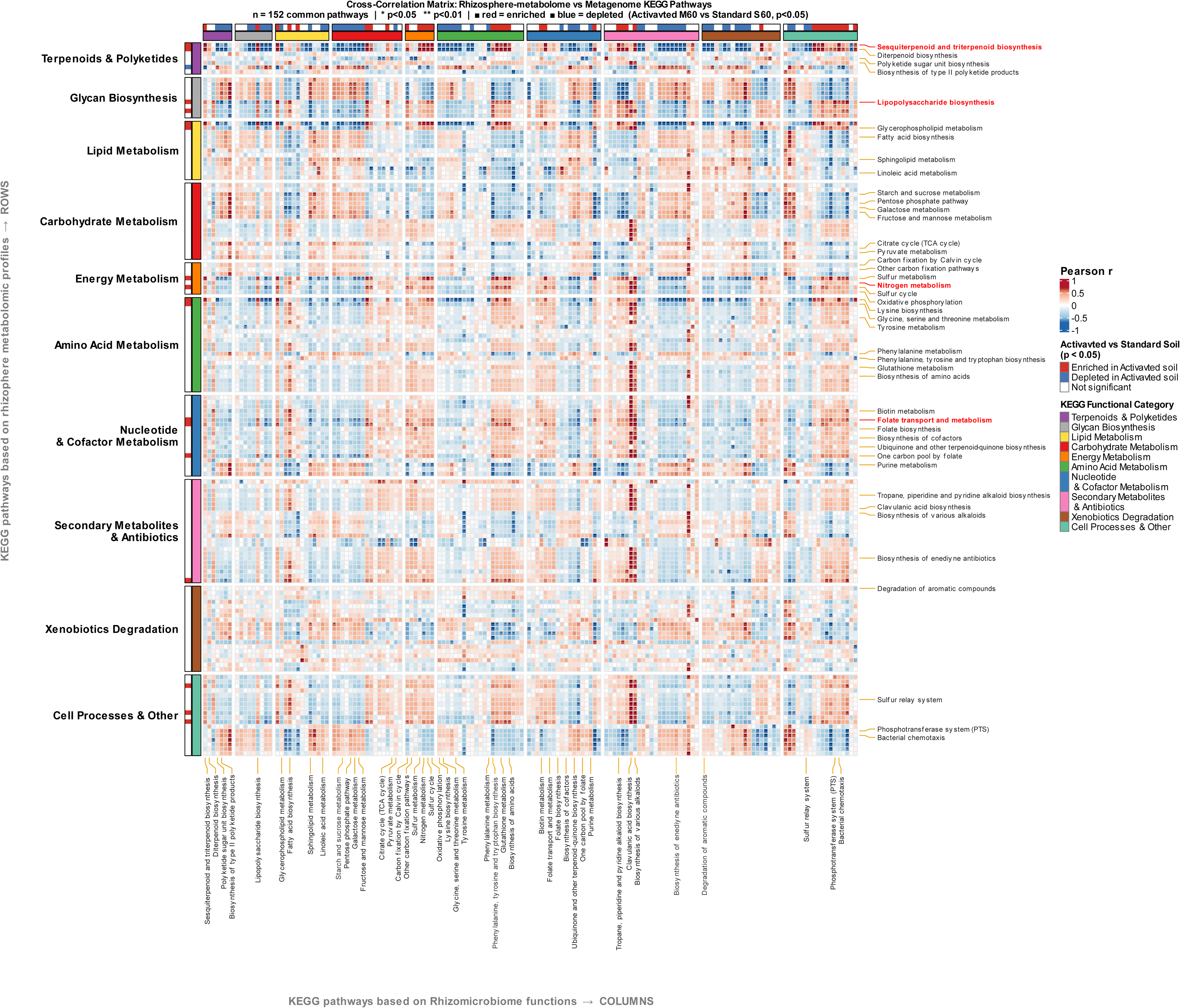
Cross-correlation matrix between the rhizosphere metabolome and metagenome functional potential. Pearson correlation analysis of 152 common KEGG metabolic pathways identified through shotgun metagenomics (columns) and untargeted metabolomics (rows). The central heatmap illustrates the correlation strength (Pearson’s r), with red and blue indicating positive and negative correlations, respectively. Significant correlations are denoted by asterisks (\**P* < 0.05, ** *P* < 0.01, *** *P* < 0.001). Pathways are clustered into 10 major biological categories, indicated by the left-side color bar (e.g., Lipid, Carbohydrate, and Amino Acid Metabolism). The outer top and right annotation bars represent the differential enrichment of pathways in mixed soil versus standard soil based on Wilcoxon rank-sum tests (*P*< 0.05); red indicates enrichment in activated soil, blue indicates depletion, and grey indicates non-significant shifts.

**Fig. S8.**
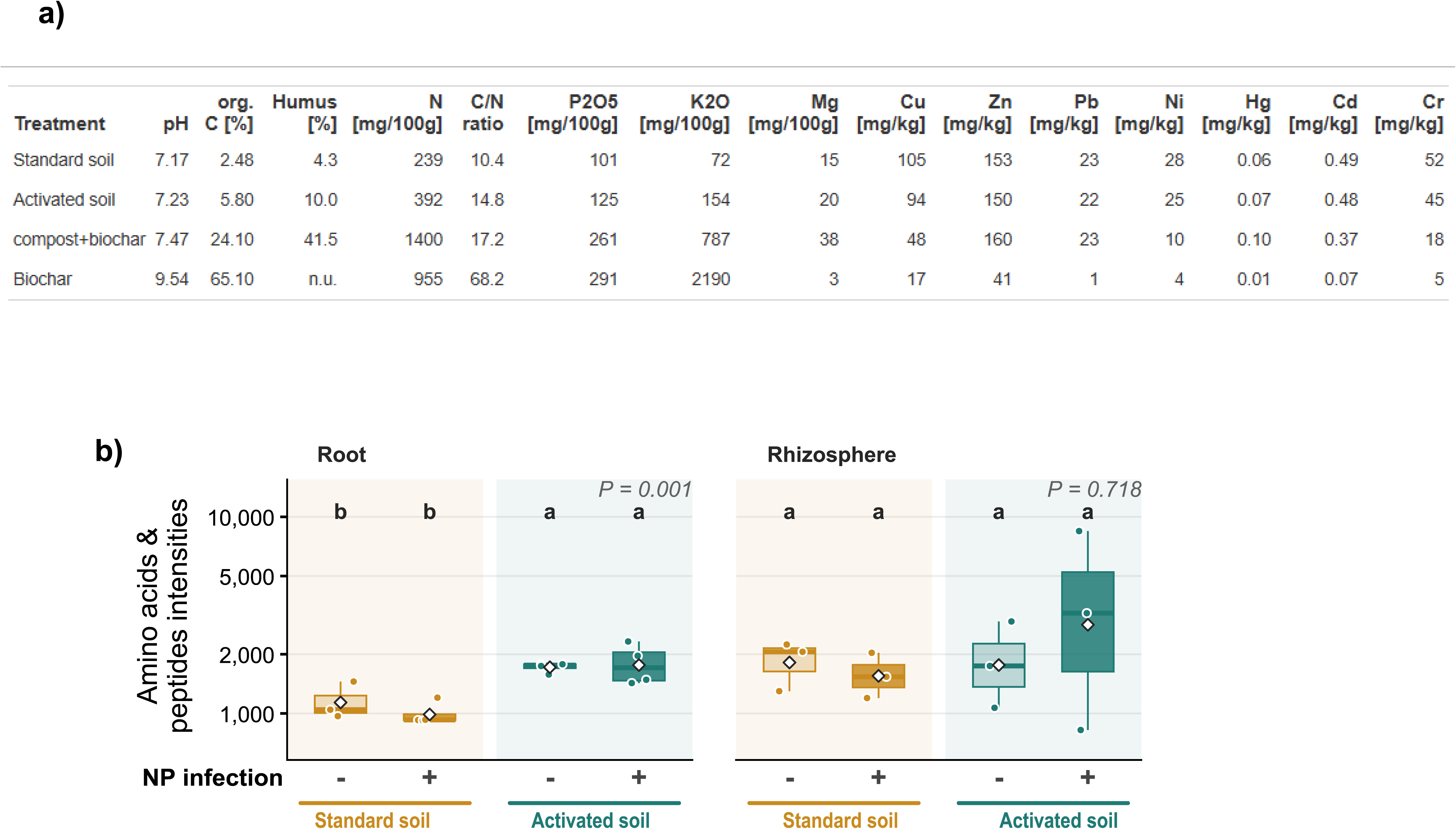
Effect of enriching the soil with compost and biochar on the soil chemical characteristics (a) and the intensity of amino acids and peptides in roots and rhizosphere (b). a) represents the chemical profiles of standard soil, activated soil and the soil amendment components, compost and biochar, which represent the 25% of the activated soil mixture. b) Box plots show the total profile intensities of amino acids and peptides detected via untargeted metabolomics in grapevine roots and the rhizosphere. Plants were grown in either standard soil or activated soil (soil enriched with compost and biochar), both with (+) and without (−) *Neofusicoccum parvum* infection. Total intensity was calculated by summing the abundances of all individually detected amino acids and peptides. Different letters refer to different significant levels using Duncan’s test, with ANOVA *P*-values indicating the level of significance for the treatment effects.

**Fig. S9.**
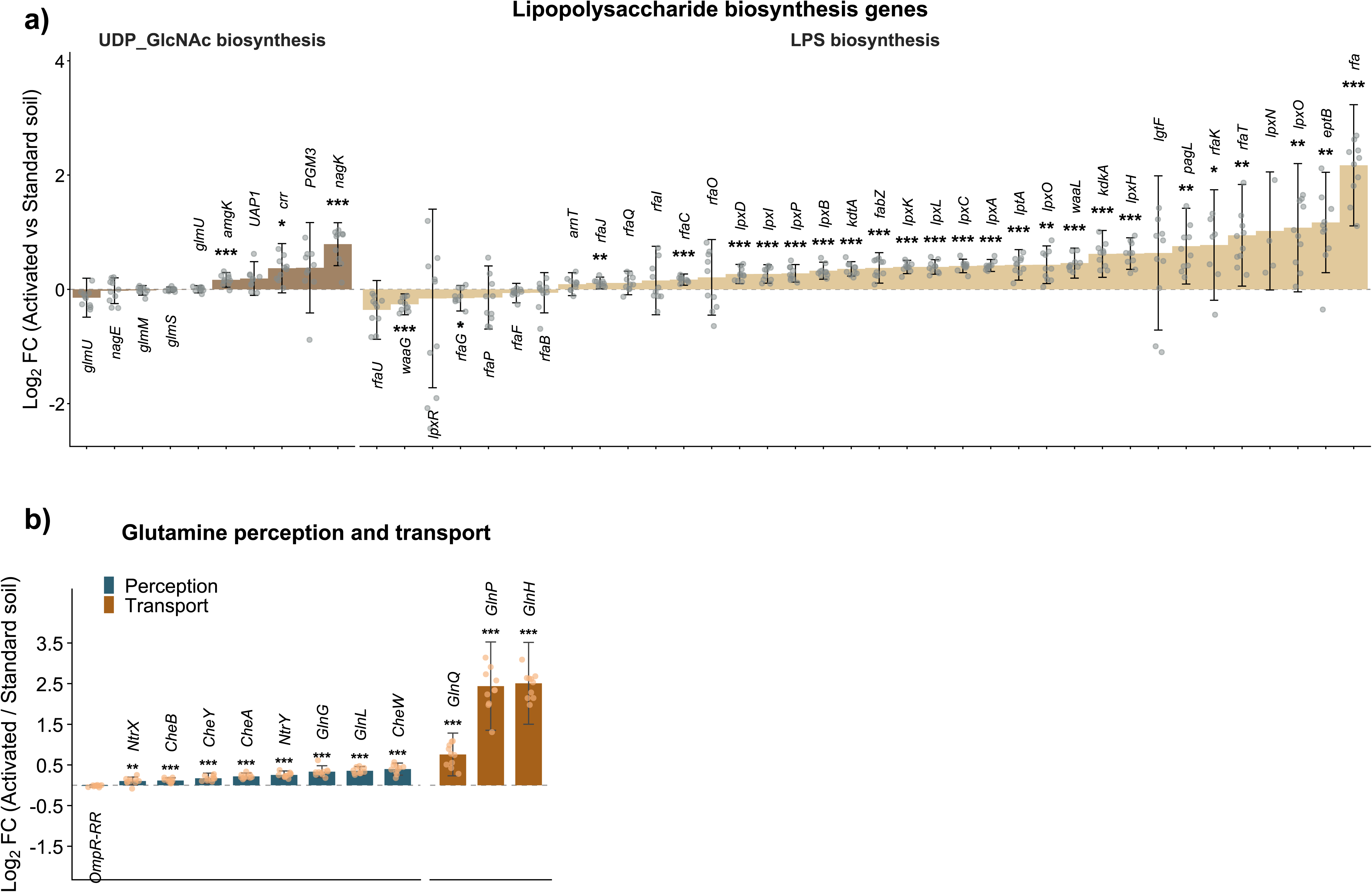
Bar plots show log2 FC of KEGG-annotated genes assigned to the biosynthesis of lipopolysaccharides (a) and glutamine perception and transport (b) in activated soil metagenomes relative to standard soil. Significant differences are indicated by asterisks: * < 0.05, ** < 0.01, *** < 0.001.

**Fig. S10.**
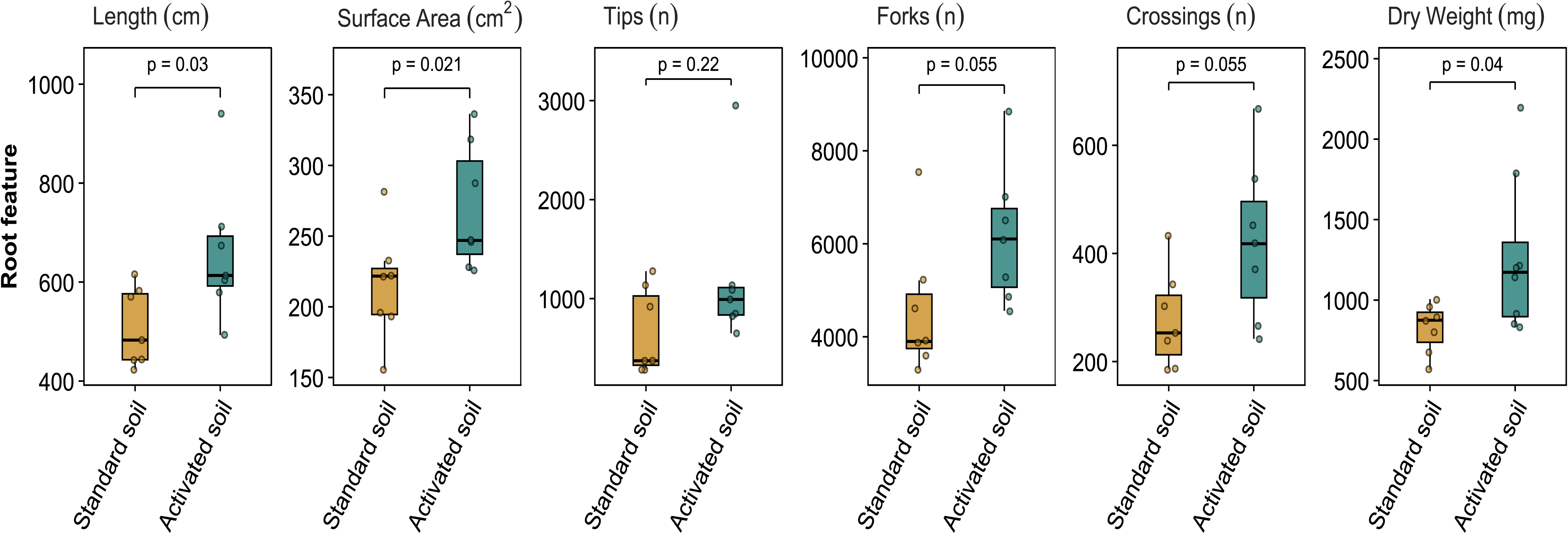
Effect of enriching the soil with compost and biochar on the root architecture: Root architecture parameters, including total length, surface area, number of tips, forks, and crossings, were quantified for eight plants per soil treatment (n = 8) using a WinRhizo scanner. Root dry weight was determined after harvesting and drying roots at 55 °C for 48 hours. P-values were calculated using t-test.

**Fig. S11.**
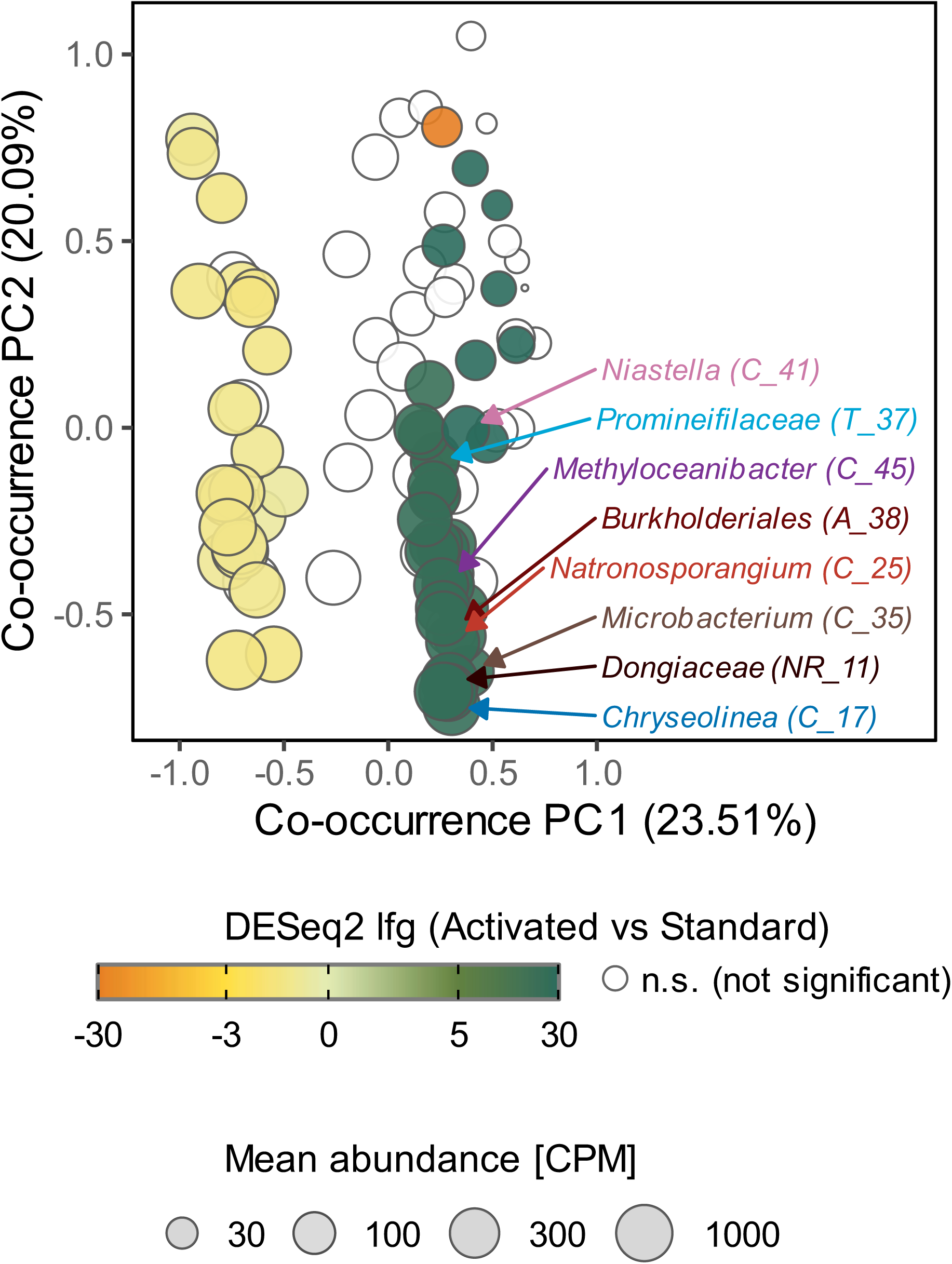
Co-occurrence PCA of 90 metagenome-assembled genomes (MAGs) from standard and activated soil based on abundance and functional potential. Each point is one MAG. MAGs are ordinated by their centered log-ratio transformed abundance profiles across the 20 soil samples (10 standard, 10 activated), combined with their functional profiles of KEGG pathways. The abundance and function blocks were scaled to contribute equally to the ordination. Axis labels give the variance explained by each principal component (PC1 23.46%, PC2 19.62%). Point colour shows the DESeq2 log2 fold change (lfg) in activated relative to standard soil. Fold change values of about ±21 to ±30 mostly belong to MAGs detected in only one soil type. Point size is proportional to mean MAG abundance across all samples (log scale). Selected MAGs are labelled with their genus name and genomic bin ID.

**Fig. S12.**
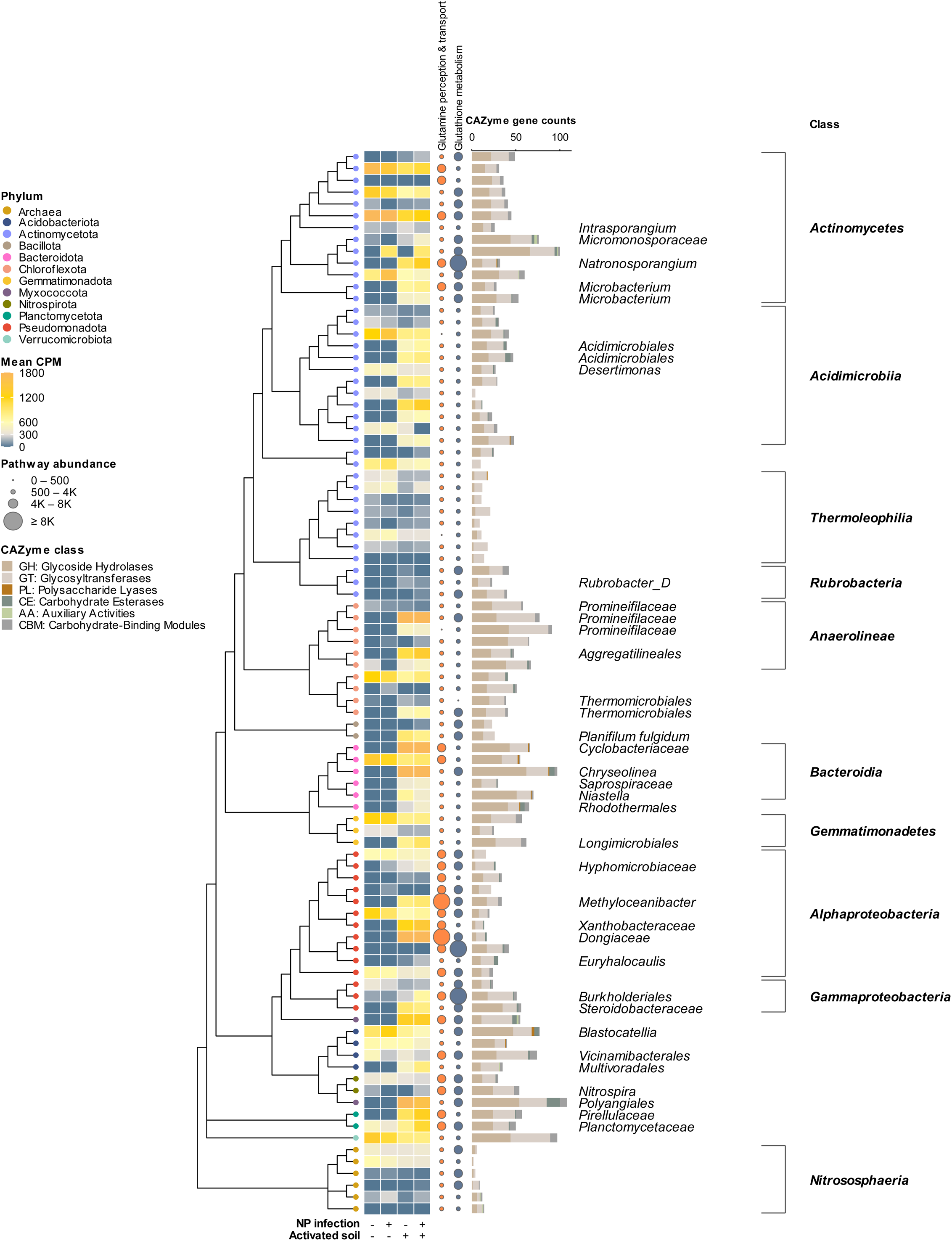
Phylogenetic distribution of glutamine perception and transport, glutathione metabolism and Carbohydrate-Active enZymes (CAZy) classes across the reconstructed MAGs. Phylogenetic tree of 90 metagenome-assembled genomes (MAGs) from rhizomicrobiome samples. Tip colours indicate phylum-level taxonomic assignment. From left to right, the columns show the mean abundance per treatment. The dot plots show, for each MAG, the summed KEGG ortholog (KO) scores of KOs passing the score thresholds for glutamine perception and transport and for glutathione metabolism. Stacked bars show the number of CAZyme genes detected per MAG, with segments for the classes GH, GT, PL, CE and AA. Labels give the lowest assigned taxon for MAGs enriched in the activated soil; brackets mark taxonomic classes with more than two MAGs.

